# The age-related decline of germline stem cells in *C. elegans* is regulated by Notch signaling

**DOI:** 10.64898/2026.12.05.771601

**Authors:** Aaron M Anderson, Sophia Nugent, Tim Schedl, Kerry Kornfeld

## Abstract

A decline in adult stem cell activity is a hallmark of mammalian aging. However, mechanisms that regulate the age-related loss of stem cells are poorly defined. We are leveraging the *Caenorhabditis elegans* germline stem cell system to understand how adult stem cell fate and activity changes during aging and discover interventions that can preserve stem cell function and promote healthy aging. We previously identified a rapid, age-related reduction in the number and activity of germline stem cells in mated hermaphrodites. Stem cells are maintained in a self-renewal fate through GLP-1/Notch signaling; the GLP-1 receptor promotes transcription of target genes in the stem cells, *lst-1* and *sygl-1*. The extent of LST-1 and SYGL-1 protein expression in the germline is reduced during aging, suggesting that Notch pathway activity declines with age. Here, we documented developmental and age-related expression patterns of the Notch target gene, *sygl-1*, at the protein, mature mRNA, and nascent mRNA levels. We discovered systematic, age-related reductions in *sygl-1* at all levels, suggesting the core Notch pathway is a control point for germline stem cell functional decline. We found that the Notch ligands, *lag-2* and *dos-3*, and receptor, *glp-1*, were necessary to maintain germline stem cells in adult animals. Increasing Notch pathway activity in germline stem cells with gain-of-function mutations in *lst-1*, *sygl-1*, or *glp-1* was sufficient to extend their functionality during aging, placing the core Notch pathway in a key regulatory role for germline stem cell aging. We analyzed the abundance of LAG-2 in the distal tip cell, a major source of Notch ligand, and found stable age-related expression levels. Our work supports a model that reduced Notch pathway activity in germline stem cells may be driven by control points downstream or parallel of Notch ligand expression, suggesting germline stem cell aging may be regulated cell autonomously in *C. elegans*.

## Introduction

Aging is characterized by progressive degeneration of tissue structure and function, which reduces the ability of organisms to reproduce and survive. Adult stem cells maintain and rejuvenate a wide range of tissues, and the progressive, age-related decline in adult stem cells is a hallmark of mammalian aging (López-Otín et al., 2023). Adult stem cell exhaustion is widespread and important – it occurs in many different tissues across a wide range of taxa (Schultz and Sinclair, 2016). However, the mechanisms of adult stem cell decline during aging are poorly defined. Stem cells proliferate and differentiate in an environment called the niche; in principle, stem cell aging might be caused by intrinsic factors in stem cells themselves (autonomous) or age-related changes in the extrinsic niche (non-autonomous) (Goodell and Rando, 2015; Oh et al., 2014). If the niche is responsible for age-related degeneration, then modulating these extrinsic factors to sustain stem cell activity could be an innovative and effective approach to maintain adult stem cells and extend health span.

The *Caenorhabditis elegans* germline stem cell system is an experimentally tractable model of adult stem cell aging *in vivo* (Hubbard and Schedl, 2019; Kocsisova et al., 2026; Scharf et al., 2021; Tolkin and Hubbard, 2021). *C. elegans* hermaphrodites have a pool of stem cells in the germline that differentiate into sperm and oocytes (Hirsh et al., 1976; Kimble and Hirsh, 1979). Because these are the only stem cells in adult worms, this system provides a unique opportunity to exploit the power of *C. elegans* to address stem cell exhaustion during aging. Germline stem cells and progenitors reside in the distal-most region of the gonad called the progenitor zone.

The stem cell pool is maintained by a niche that consists of one somatic cell - the distal tip cell (DTC) (Fig. 1A) (Hubbard and Schedl, 2019). The DTC expresses Delta/Serrate/LAG-2 (DSL)-family transmembrane ligands, LAG-2 and APX-1, that activate the GLP-1/Notch receptor on the germline stem cells (Austin and Kimble, 1987; Henderson et al., 1994; Kimble and White, 1981; Nadarajan et al., 2009; Tax et al., 1994). In addition to ligands produced by the DTC, it was recently reported that a non-canonical DOS-family secreted ligand produced by the proximal somatic gonad, DOS-3, regulates Notch signaling in germline stem cells during aging in animals with reduced insulin/IGF receptor activity (Zhang et al., 2024). Activated GLP-1 promotes the transcription of direct target genes – *lst-1* and *sygl-1* – which are redundantly necessary and individually sufficient to maintain germline stem cells throughout development and into adulthood (Chen et al., 2020; Kershner et al., 2014; Shin et al., 2017). LST-1 and SYGL-1 regulate stem cell fate via post-transcriptional repression. Through interactions with Pumilio and FBF (PUF)-family RNA-binding proteins, LST-1 and SYGL-1 suppress the translation of downstream target mRNAs (Ferdous et al., 2023a; Shin et al., 2017). *gld-1* is necessary for germline stem cell entry into meiosis (Francis et al., 1995; Hansen et al., 2004b; Jones and Schedl, 1995; Kadyk and Kimble, 1998). GLD-1 protein is kept at a low level in germline stem cells by post-transcriptional repression by LST-1 and SYGL-1. Upon loss of repression, GLD-1 levels rapidly rise to trigger meiotic entry (Fig. 1B) (Brenner & Schedl, 2016; Qiu et al., 2025). Proteins in the Notch pathway are conserved during evolution, and in *Drosophila* and mammalian stem cell systems Notch regulates self-renewal and differentiation (Koch et al., 2013; Liu et al., 2010). Moreover, an age-related decline in Notch signaling in mammalian muscle stem cells (Conboy et al., 2003) and declines in the niche for other germline stem cell systems (Boyle et al., 2007; Pan et al., 2007; Ryu et al., 2006; Zhang et al., 2006; Zhao et al., 2008) have been reported. Unlike many other stem cell systems which employ asymmetric cell division as a mechanism for self-renewal and differentiation, the *C. elegans* germline stem cell pool is defined by SYGL-1 positive cells (Hubbard and Schedl, 2019).

**Figure 1.**
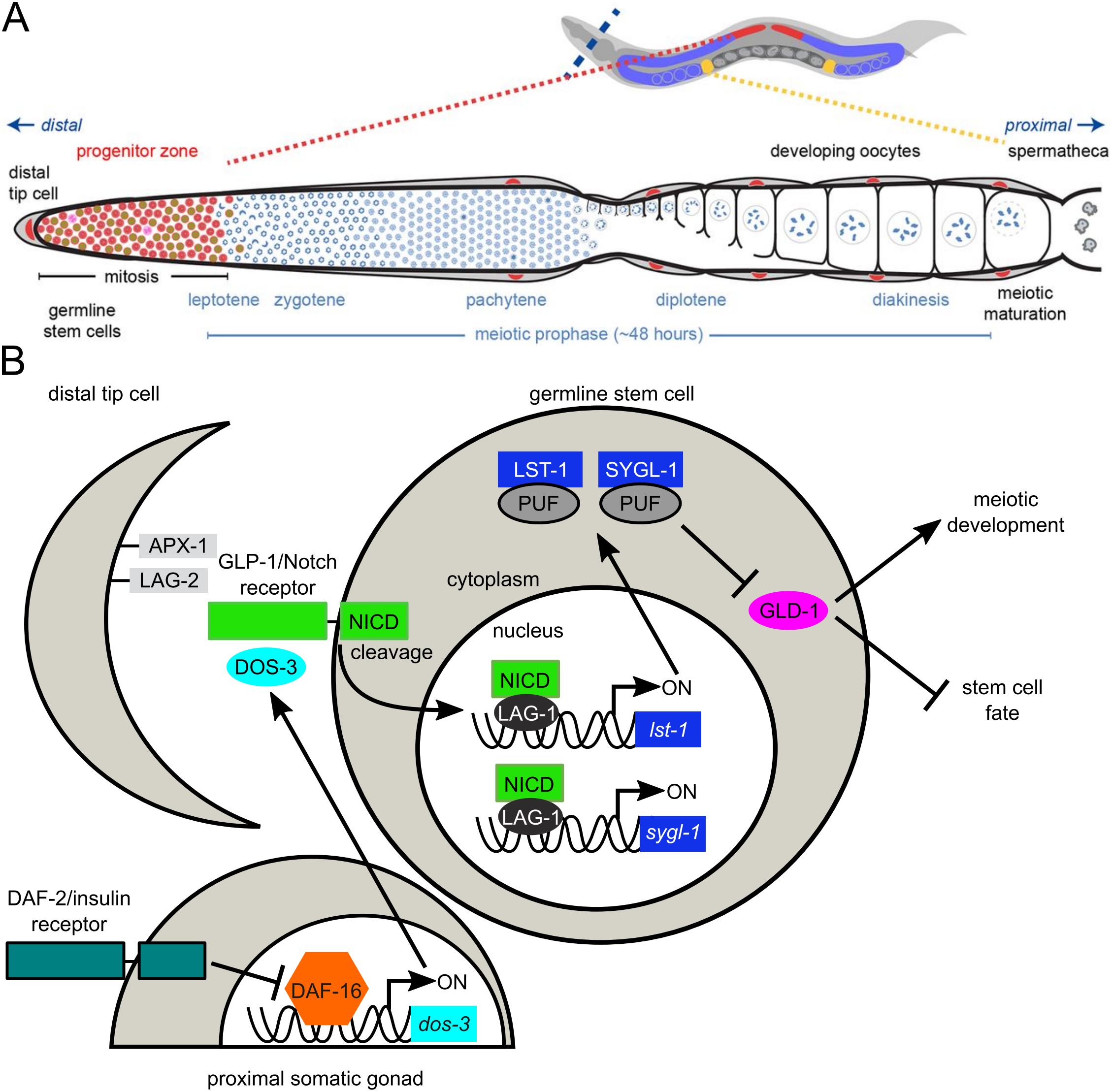
Germline stem cell fate is determined by GLP-1/Notch pathway regulation from the niche. (A) A graphical representation of the young adult *C. elegans* hermaphrodite gonad. Each worm possesses two reflexed gonad arms which extend distally from the uterus. The gonad tube consists of progressively differentiating germ cells which produce mature oocytes as they approach the proximal end. The distal gonad consists of germline stem cells and progenitors in mitosis and meiotic S-phase in a region termed the progenitor zone. A somatic distal tip cell (DTC) caps the distal end of the gonad, providing the niche environment required for the germline stem cell fate. (B) A graphical representation of the GLP-1/Notch signaling pathway in germline stem cells. The DTC and proximal somatic gonad provide ligands, LAG-2, APX-1, and DOS-3, for the GLP-1/Notch receptor on germline stem cells. Ligand binding causes GLP-1 protein cleavage, releasing the Notch intracellular domain (NICD), which translocates to the nucleus, interacts with the transcription factor LAG-1, and activates transcription of target genes, *lst-1* and *sygl-1*, in the germline stem cells. LST-1 and SYGL-1 interact with PUF RNA-binding proteins to suppress translation of GLD-1. Low GLD-1 levels prevent entry into meiotic differentiation, thereby maintaining the germline stem cell fate.

The germline stem cell system represents an assembly line of gamete production; as germ cells progress proximally away from the DTC, they progressively transition through stages of meiotic differentiation (Fig. 1A) (Lee et al., 2007). Since germline stem cells are required to maintain egg production in adult worms, it stands to reason that preserving their function may delay reproductive aging. Progeny production in self-fertile hermaphrodites is limited by the number of self-sperm produced during larval development (Klass, 1977; Ward and Carrel, 1979). Mating hermaphrodites with males provides replete sperm conditions, resulting in extended fertility.

Despite excess sperm, mated progeny production declines ∼10-fold between its maximum output on adult day 2 and day 7, preceding severe somatic aging which causes death (Hughes et al., 2007; Pickett et al., 2013). The number and activity of germline stem cells declines rapidly and progressively during aging, with decline evident by adult day 3 in mated hermaphrodites (Kocsisova et al., 2019; Qin and Hubbard, 2015). The loss of germline stem cells precedes the age-related decline in progeny production. Since germline stem cell progeny undergo a 2-day long differentiation before producing mature oocytes, this suggests their rapid decline is a major contributor to reproductive aging (Fig. 1A). The age-related decline in germline stem cells is accompanied by declines in GLP-1/Notch effector protein expression, suggesting Notch pathway activity is reduced during aging (Kocsisova et al., 2019). This change in expression is likely to be a cause of reduced activity, since ectopic expression of the *sygl-1* target gene is sufficient to extend mid-life progeny production and germline stem cell activity with age (Kocsisova et al., 2025). Together, the short lifespan, powerful genetic tools, conservation of key processes with mammals, and extensive information about germline stem cell function in young adults makes this an ideal system for modeling adult stem cell aging and reproductive aging *in vivo*.

Here we evaluated the mechanisms of the age-related decline in germline stem cells of mated hermaphrodites. We systematically analyzed the nascent mRNA, mature mRNA, and protein expression of the GLP-1/Notch target gene, *sygl-1*, during aging, observing widespread reductions at all levels. These findings support the model that the activity of the core GLP-1/Notch signaling pathway is reduced during germline stem cell aging. We assessed the function of Notch ligands, receptor, and effectors to demonstrate their necessity and sufficiency to sustain germline stem cells during aging. We examined whether Notch ligands displayed age-related expression changes in the DTC and found that LAG-2 levels were relatively stable until adult day 5, suggesting its abundance is not a cause of reduced Notch signaling activity.

Collectively, our results support a model that control points parallel to or downstream of LAG-2 expression in the DTC may regulate the age-related decline in germline stem cell number and activity.

## Results

### SYGL-1 protein levels are reduced, and GLD-1 protein levels are expanded during development and aging

Kocsisova et al (2019, 2025) reported a rapid, population-wide, and age-related reduction in the number of germ cells expressing LST-1 and SYGL-1 (Kocsisova et al., 2025, 2019). Because *lst-1* and *sygl-1* are direct GLP-1/Notch target genes, these findings suggested that an age-related reduction of Notch signaling activity in the germline is a major cause of the loss of stem cells and progenitors during aging. To evaluate the spatial regulation of Notch target gene expression during development and aging, we analyzed the expression levels of SYGL-1 and a downstream post-transcriptional target, GLD-1. Since Notch signaling activity increases SYGL-1 expression and represses GLD-1 expression, we reasoned that the reciprocal expression of these two proteins would provide sensitive information about Notch signaling strength throughout the germline (Brenner and Schedl, 2016; Lee et al., 2016; Qiu et al., 2025; Shin et al., 2017). To visualize SYGL-1 protein, we utilized a genetically engineered strain harboring a 3xOLLAS epitope tag inserted into the N-terminal end of the endogenous *sygl-1* locus (Fig. 2A) (Shin et al., 2017). We quantified the number of cells that express SYGL-1 above background (Fig. 2C) and the level of protein expression at 1-35 cell diameters (cd) from the distal end (Fig. 2E). GLD-1 protein was visualized with an anti-GLD-1 antibody and quantified as the level of protein expression at 1-35 cd (Fig. 2F) (Jones et al., 1996). We stained the germlines of L4 larvae and day 1, 3, and 5 mated adults. In day 1 adults, OLLAS::SYGL-1 expression is restricted to the first ∼12 cd of the distal germline, whereas GLD-1 is expressed at a low level in this region (Fig. 2B,D). OLLAS::SYGL-1 levels decline from 4-20 cd, whereas GLD-1 levels increase to a stable maximum level ∼20 cd from the distal end (Fig. 2E,F).

**Figure 2.**
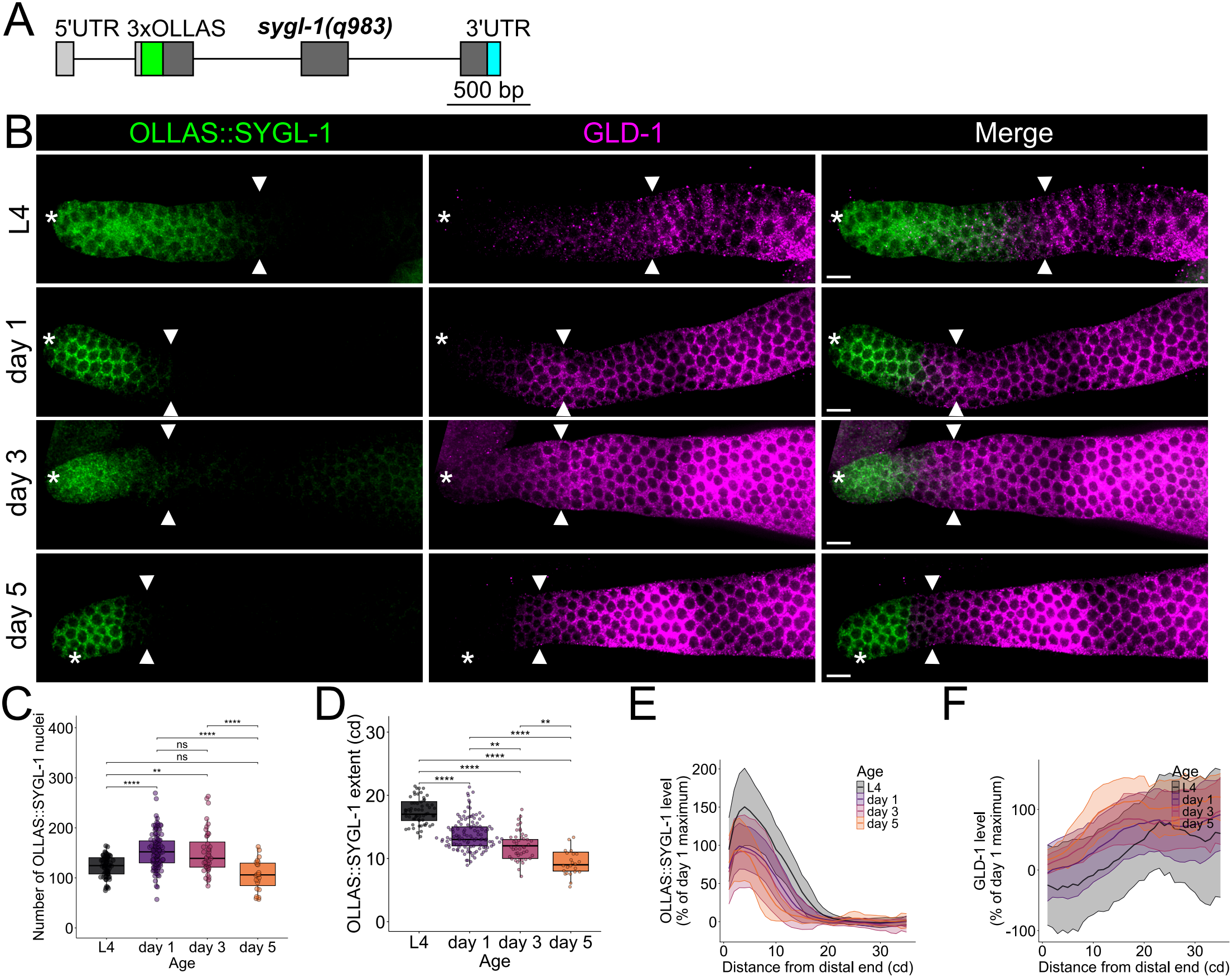
SYGL-1 expression contracts and GLD-1 expression expands in the distal germline during development and aging. (A) A cartoon of the *sygl-1(q983)* allele – boxes are exon and thin lines are introns. A 3xOLLAS epitope tag (green) was inserted at the 5’ end of the endogenous *sygl-1* gene. Scale bar is 500 base pairs. (B-E) Animals with *sygl-1(q983)* or *gld-1(0)* were dissected and stained with anti-OLLAS and anti-GLD-1 antibodies. (B) Representative distal germline staining of OLLAS::SYGL-1 and GLD-1 in L4 larvae and day 1, 3, and 5 adults. Arrowheads indicate the proximal extent of OLLAS::SYGL-1, and asterisks indicate the position of the distal tip cell (DTC) nucleus. Scale bars = 10 μm. (C) The number of OLLAS::SYGL-1 expressing nuclei in the distal gonad. (D) The extent of the OLLAS::SYGL-1 stained region quantified in cell diameters (cd) from the distal end. Data points are individual gonads, boxes represent median and interquartile range, whiskers represent full range of data excluding outliers. Kruskal-Wallis (KW) and Dunn post-hoc tests (ns indicates P>0.05, **P<0.01, ***P<0.001, ****P<0.0001). (E,F) Protein level quantification of OLLAS::SYGL-1 (E) and GLD-1 (F) across the first 35 cd of the distal germline. Gonads with *gld-1(0)* were used to subtract the background, and data were normalized to the maximum protein level of day 1 adults adjusted to 100%. Lines represent the mean and ribbons are the standard deviation. Sample sizes: L4, n = 60; day 1, n = 117; day 3, n = 44; day 5, n = 23; *gld-1(0)* day 1, n = 140 (See Figure S1 for statistical analyses of E,F).

At the developmental transition between L4 and day 1 adult, the number of OLLAS::SYGL-1 expressing cells increased from ∼125 cells to ∼150 cells (Fig. 2C). However, the extent of OLLAS::SYGL-1 was reduced ∼5 cd during the L4 to day 1 adult developmental transition, likely due to the expanding width of the germline during this time (Fig. 2D). The number of OLLAS::SYGL-1 cells did not change significantly between adult days 1 and 3, but was reduced to ∼110 cells at day 5, similar to previous reports using a FLAG::SYGL-1 engineered strain (Fig. 2C) (Kocsisova et al., 2019, 2025). Peak expression levels of OLLAS::SYGL-1 occurred at ∼3 cd and were ∼50% greater in L4 larvae compared to day 1 adults. This elevated expression was maintained to ∼20 cd (Fig. 2E). Peak OLLAS::SYGL-1 levels remained relatively stable at ∼3 cd between adult days 1, 3, and 5, but OLLAS::SYGL-1 levels were significantly reduced at day 5 at ∼10 cd (Fig. 2E; Fig. S1F). GLD-1 expression dynamics displayed a reciprocal trend to OLLAS::SYGL-1; expression levels at ∼10 cd increased progressively from the L4 stage to adult day 5 (Fig. 2E). Statistical analysis supported that these changes in OLLAS::SYGL-1 and GLD-1 expression levels throughout development and aging were significant (Fig. S1B-M). These results suggest that the age-related decline in SYGL-1 expression leads to the age-related derepression of GLD-1 in the distal-most region of the germline, resulting in earlier entry into meiosis during aging (Brenner and Schedl, 2016; Qiu et al., 2025).

### *sygl-1* mRNA abundance is reduced during aging

Our protein expression analyses suggest that reduced Notch pathway activation of target genes is a major cause of germline stem cell decline during aging. However, post-transcriptional regulation of the Notch target genes may also play a role in germline stem cell aging, including the stability and/or translation of the mRNA. To examine this possibility, we used single molecule fluorescence *in situ* hybridization (smFISH) with probes designed to hybridize to the exons of the *sygl-1* transcript. smFISH produces foci representing individual RNA molecules. Detecting *sygl-1* exons allowed us to determine total mRNA abundance in the germline, producing single molecule foci both for nascent and pre-exported mRNA within the nuclei and mature mRNA in the cytoplasm (Fig. 3A) (Lee et al., 2016). We analyzed the abundance of *sygl-1* mRNA with the exon probe smFISH at adult days 1, 3, and 5. In day 1 adults, *sygl-1* exon foci were concentrated in the first ∼10 cd of the distal germline (Fig. 3B). The number of *sygl-1* exon foci localized both within the cytoplasm or nuclei progressively decreased as distance from the distal end increased (Fig. 3C,D), similar to previous reports using *sygl-1* exon smFISH in day 1 adults (Lee et al., 2016). The number of *sygl-1* exon cytoplasmic foci was relatively stable between adult days 1 and 3 but decreased ∼17% at adult day 5 in the first 5 cd of the distal end (Fig. 3C). Similarly, the number of *sygl-1* exon nuclear foci in the first 5 cd was reduced ∼33% at adult days 3 and 5 relative to day 1 (Fig. 3D). Together, these data support the hypothesis that *sygl-1* mRNA levels are reduced via transcriptional regulation during aging. Surprisingly, we found that the number of *sygl-1* exon cytoplasmic foci was ∼50% higher >10 cd from the distal end at adult days 3 and 5 compared to day 1 (Fig. 3C). Statistical analysis of the number of *sygl-1* exon foci supported that these age-related changes were significant (Fig. S2B-G). Similar to the changes in OLLAS::SYGL-1 protein levels during aging, these data suggest that there is an age-related loss in the total *sygl-1* mRNA abundance in the distal germline, consistent with the model that Notch pathway activity is reduced during aging. The elevated cytoplasmic *sygl-1* mRNA abundance observed in the proximal region suggests that there is an age-related loss of post-transcriptional repression occurring in this region.

**Figure 3.**
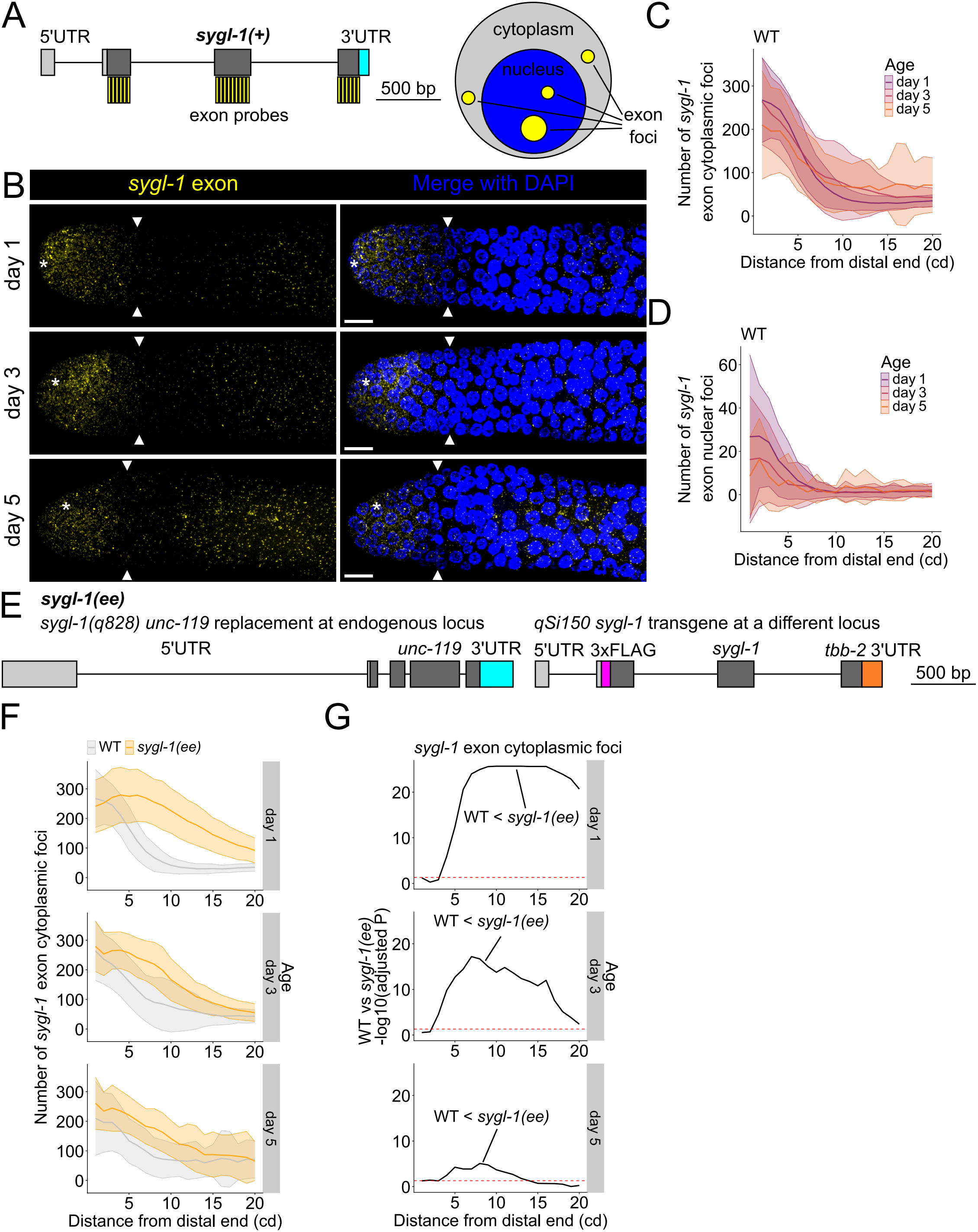
Enhanced *sygl-1* mRNA stability is sufficient to maintain mature *sygl-1* mRNA abundance during aging. (A) A graphical representation of the *sygl-1* coding region with single molecule fluorescence *in situ* hybridization (smFISH) probes designed to hybridize with the exons of *sygl-1*. This method labels both nascently transcribed and processed mRNA molecules as individual foci localized within the germ cell nuclei and cytoplasm. WT animals were dissected and hybridized with the *sygl-1* exon probes. (B) Representative germline images of smFISH using a probe set that hybridizes with the exons of *sygl-1* in day 1, 3, and 5 WT adults. Arrowheads indicate the proximal extent of the *sygl-1* exon probes and asterisks indicate the position of the distal tip cell (DTC) nucleus. Scale bars = 10 μm. (C,D) The number of *sygl-1* exon cytoplasmic (C) and nuclear (D) foci across the first 20 cd of the distal germline in day 1, 3, and 5 WT adults (See Figure S2 for statistical analyses of C,D). The number of *sygl-1* exon cytoplasmic foci is elevated >10 cd from the distal end at adult days 3 and 5. We did not observe increased *sygl-1* nuclear foci in this region, suggesting cytoplasmic *sygl-1* mRNA is not effectively downregulated during aging. (E) A graphical representation of the *sygl-1(ee)* allele used in this study. *sygl-1(ee)* contains the *q828* allele where the endogenous *sygl-1* is substituted with *unc-119* and the *qSi150* transgene of *sygl-1* with *tbb-2* 3’UTR. WT and *sygl-1(ee)* animals were dissected and hybridized with the *sygl-1* exon probes. (F) The number of *sygl-1* cytoplasmic foci across the first 20 cd of the distal germline in day 1, 3, and 5 WT and *sygl-1(ee)* adults. Lines represent the mean and ribbons are the standard deviation. (G) The - log10(adjusted P) comparing the number of *sygl-1* exon cytoplasmic foci in WT to *sygl-1(ee)* at adult days 1, 3, and 5 across the first 20 cd of the distal germline. The directionality of change is annotated on the graph. Kruskal-Wallis (KW) and Dunn post-hoc tests (the red dashed lines indicate P = 0.05). -log10(adjusted P-values) greater than the red dashed lines were considered statistically significant. Sample sizes: WT day 1, n = 78; *sygl-1(ee)* day 1, n = 94; WT day 3, n = 90; *sygl-1(ee)* day 3, n = 75; WT day 5, n = 21; *sygl-1(ee)* day 5, n = 32.

### Ectopic expression of *sygl-1* is sufficient to elevate cytoplasmic *sygl-1* mRNA levels during aging

To test whether ectopic expression of *sygl-1* is sufficient to delay the loss *sygl-1* mRNA during aging, we utilized a strain with a deletion of the entire endogenous *sygl-1* coding sequence, *sygl-1(del)*, and containing a single-copy *sygl-1* transgene of where the 3’ untranslated region (3’UTR) from the *tbb-2* gene has been swapped (hereafter referred as *sygl-1(ee)*) (Fig. 3E). The *tbb-2* 3’UTR has been shown to have ubiquitous/unregulated expression throughout the entire germline (Merritt et al., 2008). Previous reports indicate that this manipulation causes ectopic expression of SYGL-1 in more proximal regions of the germline, likely due to increased stability and/or translation of the *sygl-1* mRNA (Shin et al., 2017). We analyzed the *sygl-1* mRNA abundance of animals with *sygl-1(ee)* by smFISH of *sygl-1* exons at adult days 1, 3, and 5. In day 1 adults, cytoplasmic *sygl-1* exon foci >5 cd from the distal end were increased ∼5-fold with *sygl-1(ee)* compared to WT germlines. These elevated proximal *sygl-1* cytoplasmic foci were retained in day 3 and 5 adults, albeit only ∼2.5-fold and ∼2-fold compared to age-matched WT germlines, respectively (Fig. 3F). Statistical analysis of *sygl-1(ee)* compared to WT supported that the elevated cytoplasmic *sygl-1* mRNA level was significant (Fig. 3G). Importantly, we did not observe a significant change in the number of nuclear *sygl-1* exon foci between WT and *sygl-1(ee)*, suggesting that replacing the 3’UTR only enhances the stability of mature *sygl-1* mRNA in the cytoplasm (Fig. S2H,I). These data are consistent with our previous work suggesting that *sygl-1(ee)* is sufficient to extend the age-related decline in SYGL-1 protein expression, progenitor zone length, meiotic entry, and mid-life progeny production (Kocsisova et al., 2025). Our analysis of the cytoplasmic *sygl-1* mRNA abundance and its regulation by the 3’UTR indicate that in addition to a transcriptional downregulation during aging, *sygl-1* may be downregulated post-transcriptionally via mRNA stability and/or translation.

### Nascent transcriptional activation of *sygl-1* is reduced during development and aging

Our previous analysis of GLP-1/Notch pathway activity relied on protein and total mRNA expression analysis of downstream effectors, raising the possibility of post-transcriptional regulation of these entities as a control point. To directly assess whether transcriptional regulation of the Notch target gene, *sygl-1*, is changing during development and aging, we utilized smFISH analysis of nascent mRNA molecules. To analyze newly synthesized *sygl-1* mRNA, we used smFISH probes designed to hybridize with the intron regions of the transcript, labeling only the nuclear pre-mRNA. We also used probes designed to hybridize to the introns of a gene shown not to be transcriptionally regulated by GLP-1/Notch signaling, *let-858*, as a specificity control (Fig. 4A) (Chen et al., 2020; Lee et al., 2016). We conducted smFISH analysis of *sygl-1* and *let-858* in L4 larvae and day 1, 3, and 5 adults. We found that *sygl-1* and *let-858* intron foci were sporadic and localized within germ cell nuclei (Fig. 4B). The *sygl-1* intron probe was predominantly restricted to the first ∼10 cd from the distal end in day 1 adults, with the percentage of nuclei possessing at least one *sygl-1* intron focus progressively declining away from the distal end (Fig. 4D). In contrast, the *let-858* intron foci did not display a spatial pattern in the germline and were uniformly detected across the first 10 cd from the distal end (Fig. 4B, Fig. S3H). These data are largely in line with previous smFISH analysis of day 1 adults using intron probes for *sygl-1* and *let-858* (Lee et al., 2016).

**Figure 4.**
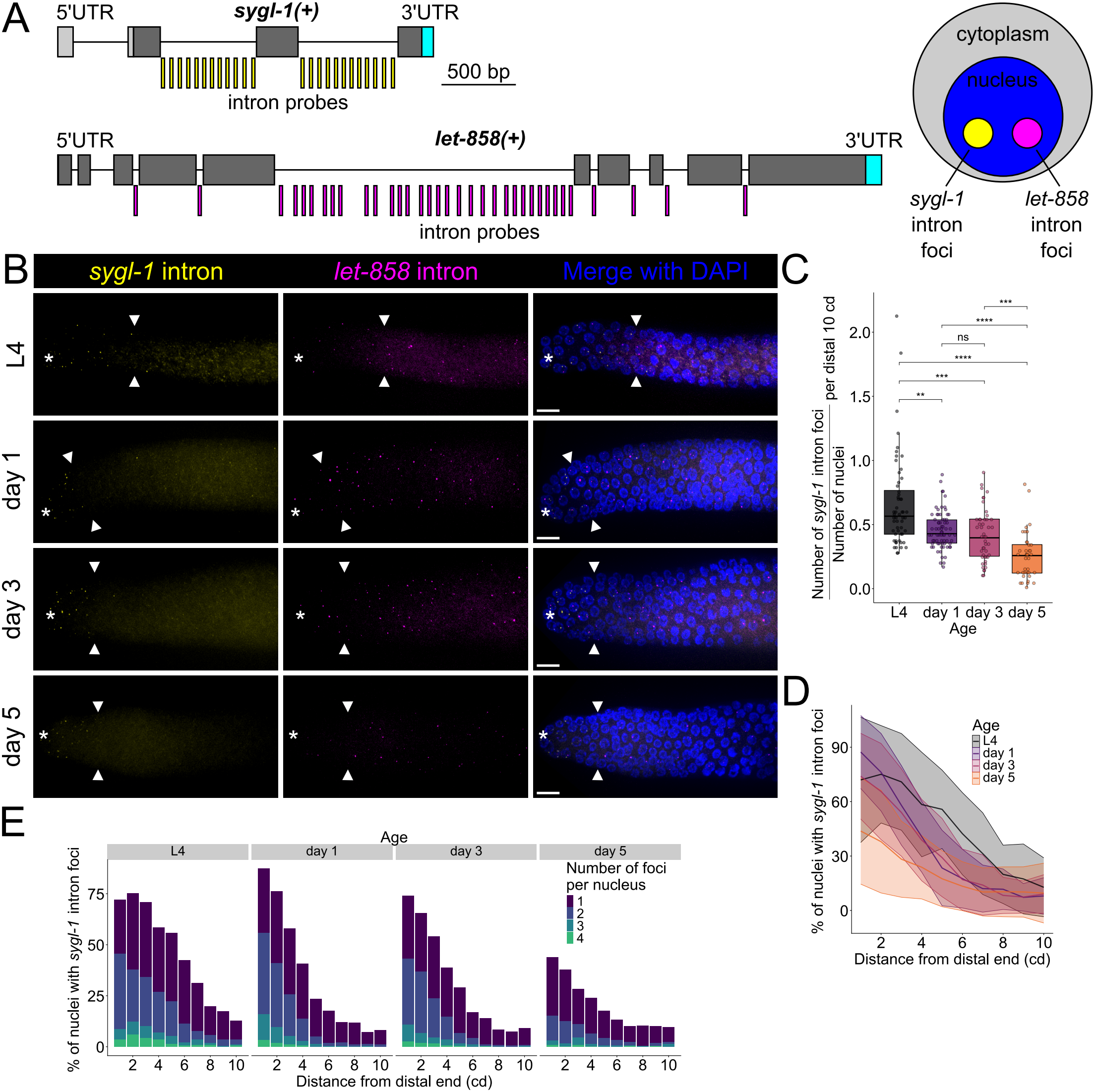
Nascent transcription of *sygl-1* declines during development and aging. (A) Graphical representations of the *sygl-1* and *let-858* coding regions with single molecule fluorescence *in situ* hybridization (smFISH) probes designed to hybridize with the introns of each gene. This method labels nascently transcribed mRNA molecules as individual foci localized within the germ cell nuclei. WT animals were dissected and hybridized with the *sygl-1* and *let-858* intron probes. (B) Representative germline images of smFISH using probe sets that hybridize with the introns of *sygl-1* and *let-858* in L4 larvae and day 1, 3, and 5 adults. Arrowheads indicate the proximal extent of the *sygl-1* intron probes and asterisks indicate the position of the distal tip cell (DTC) nucleus. Scale bars = 10 μm. (C) The total number of *sygl-1* intron foci divided by the total number of nuclei in the first 10 cell diameters (cd) of the distal germline. Data points are individual gonads, boxes represent median and interquartile range, whiskers represent full range of data excluding outliers. Kruskal-Wallis (KW) and Dunn post-hoc tests (ns indicates P>0.05, **P<0.01, ***P<0.001, ****P<0.0001). (D) The percentage of nuclei with at least 1 *sygl-1* intron focus across the first 10 cd of the distal germline. Lines represent the mean and ribbons are the standard deviation (See Figure S3 for statistical analysis of D). (E) The percentage of nuclei with 1, 2, 3, or 4 *sygl-1* intron foci across the first 10 cd of the distal germline. Foci were assigned to nuclei and nuclei assigned to cell rows by nearest neighbor analysis. Bars represent the mean percentages. Sample sizes: L4, n = 56; day 1, n = 71; day 3, n = 47; day 5, n = 38.

To quantify RNA foci from smFISH, we used a semi-automated image analysis pipeline to detect foci and assign them to nuclei. We reasoned that transcription of nascent RNA molecules detected with the intron probes occurs on a per-nucleus basis. Therefore, we quantified the number of nuclei within the first 10 cd of the distal end and assigned each focus to a nucleus by nearest neighbor analysis (see Materials and Methods). Importantly, the number of *sygl-1* intron foci automatically detected was nearly depleted in animals with *sygl-1(del)*. However, ∼10% of nuclei with *sygl-1(del)* possessed detectable foci, suggesting that low levels of false positives are detected by our automated method (Fig. S3O,P).

To assess nascent transcriptional activity of *sygl-1* throughout the stem cell region, we divided the number of *sygl-1* intron foci by the number of nuclei in the first 10 cd of the distal end. By this metric, we observed that nascent *sygl-1* transcription was ∼50% higher at L4 compared to adult day 1, indicating reduced *sygl-1* transcription during this developmental change. When examining adult age-related changes, nascent *sygl-1* appeared stable between adult days 1 and 3 but reduced ∼50% at day 5 (Fig. 4C). We next analyzed the spatial distribution of the nascent *sygl-1* and *let-858* mRNA across the first 10 cd of the distal end. The elevated percentage of nuclei possessing *sygl-1* intron foci in L4 larvae were largely 3-7 cd from the distal end, whereas the reduced percentage in day 5 adults was within the first 4 cd (Fig. 4D). Importantly, we observed a mild reduction in the percentage of nuclei with at least one *let-858* focus at adult days 3 and 5, suggesting a partial loss of transcriptional activity in the germline not specific to GLP-1/Notch pathway activity (Fig. S3H). Statistical analysis of the spatial distributions of the percentage of nuclei with *sygl-1* or *let-858* intron foci supported that the changes we observed during development and aging were significant (Fig. S3B-G,I-N). Since germline stem and progenitor nuclei are diploid and the majority of progenitor zone cycling cells are in G2 (Fox et al., 2011), each nucleus may produce 0-4 nascent *sygl-1* mRNA. We quantified the percentage of nuclei possessing 1, 2, 3, or 4 *sygl-1* intron foci relative to its distance from the distal end.

The majority of nuclei possessing *sygl-1* foci displayed 1 or 2 foci, and a small proportion of nuclei displayed 3 or 4 foci at L4 and adult days 1 and 3. The distributions of the number of foci per nucleus appeared to be proportionally reduced in day 5 adults (Fig. 4E). The changes in *sygl-1* nascent transcription we observed with smFISH were largely similar to changes in OLLAS::SYGL-1 protein expression and *sygl-1* exon mRNA abundance we observed during development and aging (Fig. 2, Fig. 3). Together, these data support the hypothesis that Notch pathway transcriptional activation of *sygl-1* is reduced at the developmental transition from L4 to adult day 1 and declines progressively further during adult aging.

### Gain of LST-1 activity is sufficient to extend germline stem cell function during aging

Since Notch target gene transcription appeared to be reduced in the germline during aging, we wondered if increasing target gene activity is sufficient to preserve stem cell function. To this end, we utilized a gain-of-function allele of the GLP-1/Notch target gene, *lst-1*, harboring missense mutations which substitute two cystine residues for serines and a 3xV5 tag inserted at the C-terminus of the endogenous locus (hereafter referred as *lst-1(ZnF)*) (Fig. 5A). These missense changes disrupt the function of the zinc finger domain in *lst-1*, which is responsible for negative feedback regulation of Notch target gene transcriptional activity (Ferdous et al., 2023b). We compared LST-1 expression and the progenitor zone size of animals with *lst-1(ZnF)* to those with *lst-1*::V5 alone at adult days 1, 3, and 5. We stained the germlines of these animals with antibodies to detect LST-1::V5 and WAPL-1 to analyze Notch signaling activity and the progenitor zone size, respectively (Mohammad et al., 2018; Shin et al., 2017). If the declining Notch target gene expression we observed was a cause of the age-related decline in germline stem cells, then we predicted that increasing this expression with *lst-1(ZnF)* may be sufficient to extend the lengths of the LST-1::V5 domain and progenitor zone during aging. We found that the extent of the LST-1::V5 region was ∼5-fold longer with *lst-1(ZnF)* compared to controls at adult day 1. This extended LST-1::V5 expression was retained in day 3 and 5 adults with *lst-1(ZnF)*, albeit only ∼2-fold longer compared to age-matched controls (Fig. 5B,C). The progenitor zone length remained ∼3 cd longer in animals with *lst-1(ZnF)* relative to controls at all ages analyzed (Fig. 5B,D). We did not detect a statistically significant change in mated progeny production in animals with *lst-1(ZnF)* compared to WT (Fig. S4D,E). These findings suggest that upregulating Notch target gene activity with *lst-1(ZnF)* is sufficient to preserve germline stem cell function during aging, although it is not sufficient to extend the reproduction of mated animals.

**Figure 5.**
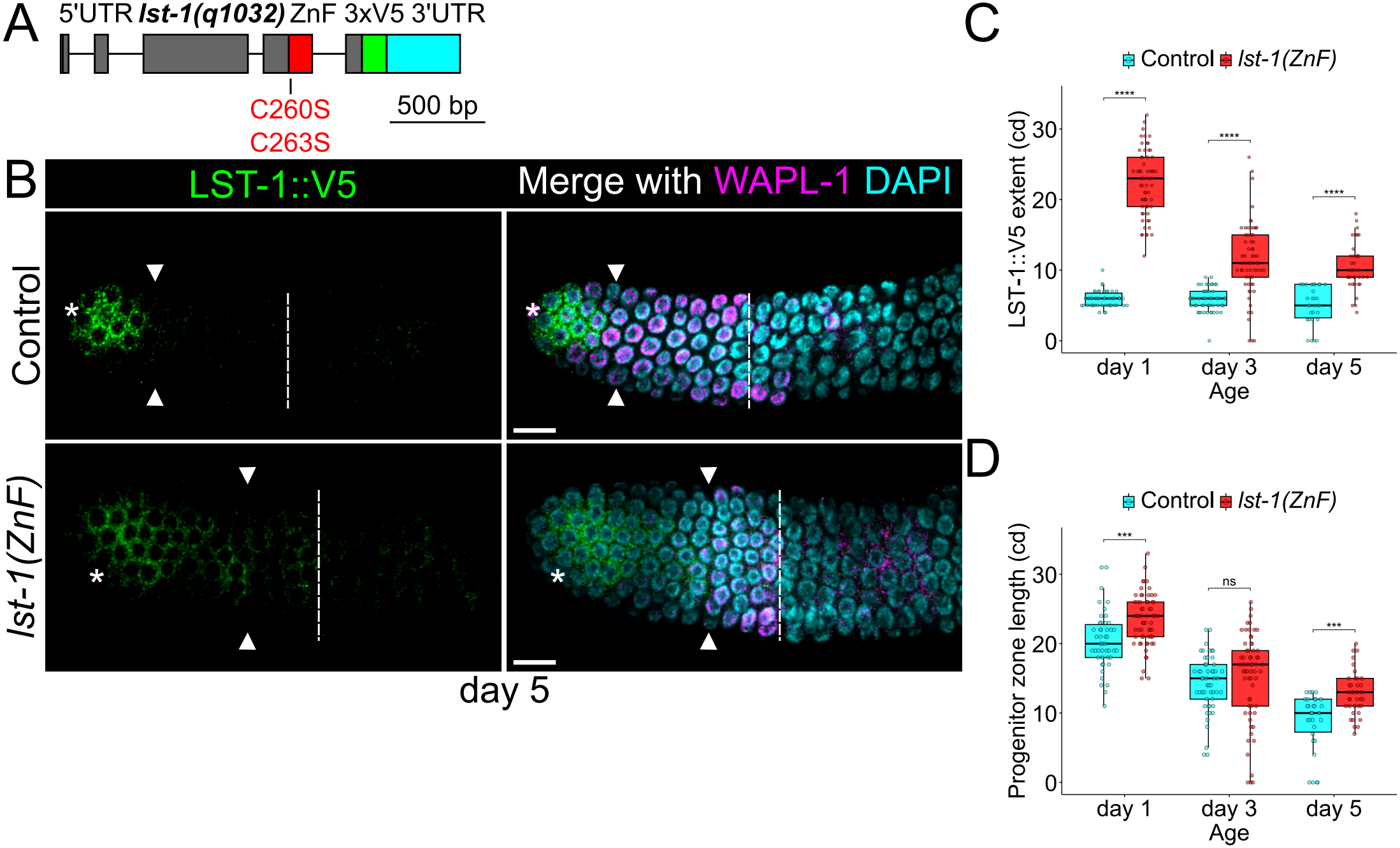
Gain of LST-1 expression is sufficient to preserve germline stem cells during aging. (A) A graphical representation of the *lst-1(ZnF)* allele used in this study. *lst-1(ZnF)* contains serine substitutions at two critical cysteine residues in the zinc finger domain and a 3xV5 epitope tag inserted into the 3’ end of the endogenous *lst-1* gene. Animals with *lst-1*::V5 or *lst-1(ZnF)* were dissected and stained with anti-V5 and anti-WAPL-1 antibodies. (B) Representative distal germline staining of LST-1::V5 and WAPL-1 day 5 control and *lst-1(ZnF)* adults. Arrowheads indicate the proximal extent of LST-1::V5, dashed lines indicate the proximal boundary of the progenitor zone, and asterisks indicate the position of the distal tip cell (DTC) nucleus. Scale bars = 10 μm. (C,D) The extent of the LST-1::V5 stained region (C) and the progenitor zone length (D) quantified in cell diameters (cd) from the distal end. Data points are individual gonads, boxes represent median and interquartile range, whiskers represent full range of data excluding outliers. Kruskal-Wallis (KW) and Dunn post-hoc tests (ns indicates P>0.05, ***P<0.001, ****P<0.0001). Sample sizes: Control day 1, n = 46*; lst-1(ZnF)* day 1, n = 61; Control day 3, n = 52; *lst-1(ZnF)* day 3, n = 62; Control day 5, n = 30*; lst-1(ZnF)* day 5, n = 37.

### Notch ligand and receptor are required to maintain stem cells in the adult germline

GLP-1/Notch pathway activity is largely regulated by the expression of ligands from the DTC binding and activating the GLP-1 receptor on germline stem cells. Prominent transmembrane ligands in the DTC include LAG-2 and APX-1, although other DSL-family and DOS-family transmembrane and secreted ligands may play a role in Notch signaling in the germline (Chen and Greenwald, 2004; Henderson et al., 1994; McGovern et al., 2009; Nadarajan et al., 2009; Tax et al., 1994; Zhang et al., 2024). An age-related decline in transcriptional activation of *sygl-1* suggests that core Notch pathway activity (ligand binding to receptor and receptor activation) is a major point of control for sustaining germline stem cells during aging. To examine the function of Notch ligands, *lag-2* and *apx-1*, and receptor, *glp-1*, in adults, we utilized temperature-sensitive loss-of-function *(ts-lf)* alleles for all of these genes (Chuang et al., 2025; Kodoyianni et al., 1992; Lambie and Kimble, 1991). By shifting animals from permissive (15°C) to restrictive (25°C) temperature at adult day 1, we conditionally inactivated LAG-2, APX-1, and GLP-1 until adult day 3. We then analyzed the consequence of removing Notch ligand or receptor activity prior to and after the temperature shift on germline stem cells and progenitors (Fig. 6A). We stained the germlines of these animals with antibodies specific to detect OLLAS::SYGL-1 and WAPL-1. If either Notch ligand or receptor were necessary for maintaining germline stem cells in adults, then we expected that their inactivation at the restrictive temperature would deplete OLLAS::SYGL-1 expressing cells and the progenitor zone. If any of these genes were not necessary for maintaining the stem cells, then we expected to not observe changes in the lengths of the OLLAS::SYGL-1 domain or progenitor zone at the restrictive temperature.

**Figure 6.**
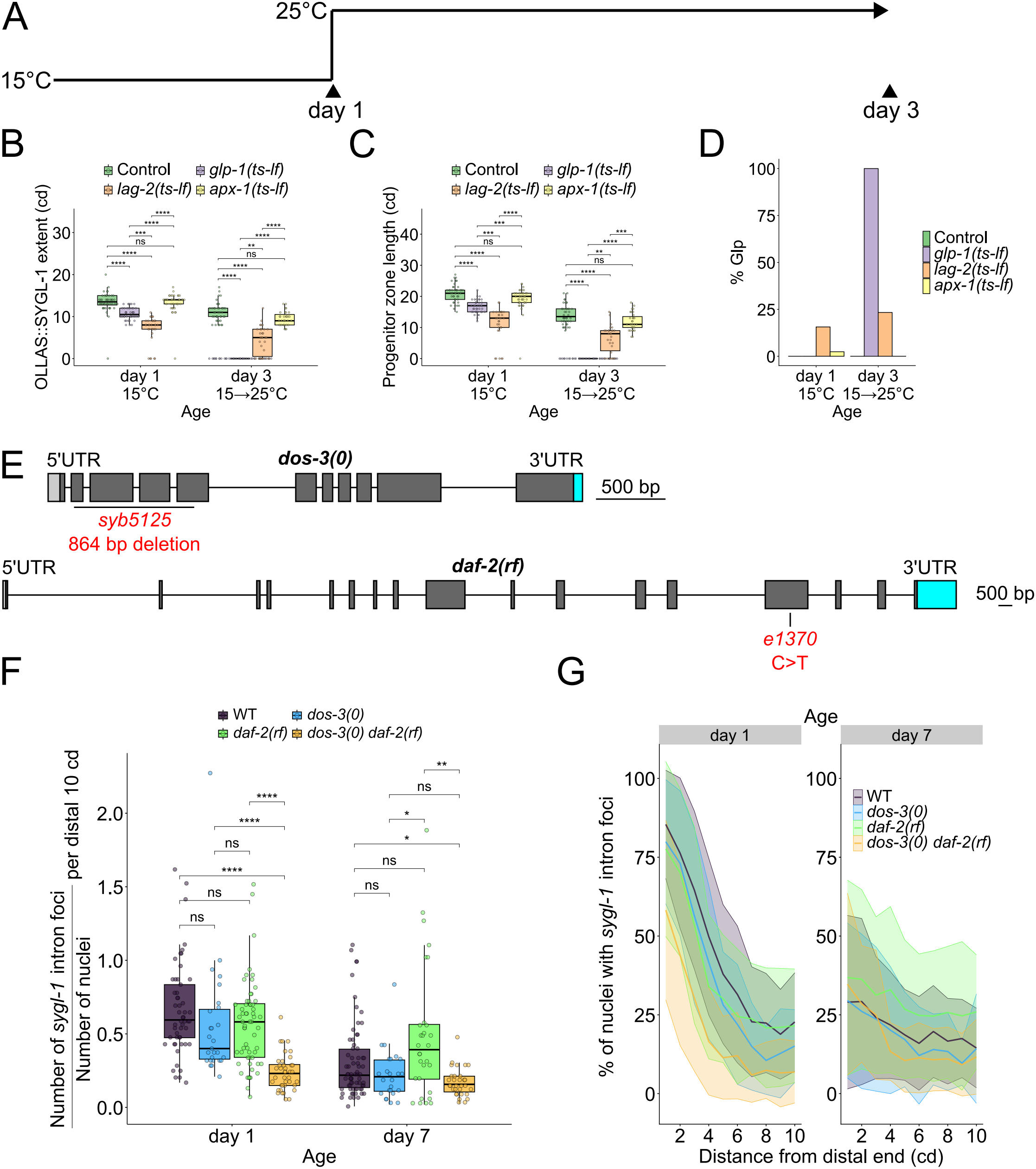
Notch ligands and receptor are required for maintaining germline stem cells in adults. (A) A graphical representation of the temperature regimen used to inactivate *glp-1(ts-lf)*, *lag-2(ts-lf)*, and *apx-1(ts-lf)* in adults. Animals were raised at 15°C until adult day 1 and shifted to 25°C until adult day 3. Animals with OLLAS::*sygl-1*, OLLAS::*sygl-1; glp-1(ts-lf)*, OLLAS::*sygl-1; lag-2(ts-lf)*, or OLLAS::*sygl-1; apx-1(ts-lf)* were dissected and stained with anti-OLLAS and anti-WAPL-1 antibodies at adult days 1 and 3. (B,C) The extent of the OLLAS::SYGL-1 stained region (B) and the progenitor zone length (C) quantified in cell diameters (cd) from the distal end. Data points are individual gonads, boxes represent median and interquartile range, whiskers represent full range of data excluding outliers. Kruskal-Wallis (KW) and Dunn post-hoc tests (ns indicates P>0.05, **P<0.01, ***P<0.001, ****P<0.0001). (D) Bars representing the percentage of gonads lacking germline progenitor cells, indicating that they are germline proliferation defective (Glp). Sample sizes: Control day 1, n = 44; *glp-1(ts-lf)* day 1, n = 42; *lag-2(ts-lf)* day 1, n = 32; *apx-1(ts-lf)* day 1, n = 42; Control day 3, n = 42; *glp-1(ts-lf)* day 3, n = 38*; lag-2(ts-lf)* day 3, n = 30; *apx-1(ts-lf)* day 3, n = 31. (E) Graphical representations of the *dos-3(0)* and *daf-2(rf)* alleles used in this study. *dos-3(0)* is the *syb5125* allele containing an 864 bp deletion spanning exons 2-5 with a predicted null effect. *daf-2(rf)* is the *e1370* allele containing a C to T substitution in exon 14 causing partial loss-of-function. WT, *dos-3(0)*, *daf-2(rf)*, and *dos-3(0) daf-2(rf)* animals were dissected and hybridized with *sygl-1* and *let-858* intron probes. (F) The total number of *sygl-1* intron foci divided by the total number of nuclei in the first 10 cell diameters (cd) of the distal germline. Data points are individual gonads, boxes represent median and interquartile range, whiskers represent full range of data excluding outliers. Kruskal-Wallis (KW) and Dunn post-hoc tests (ns indicates P>0.05, *P<0.05, **P<0.01, ****P<0.0001). (G) The percentage of nuclei with at least 1 *sygl-1* intron focus across the first 10 cd of the distal germline. Lines represent the mean and ribbons are the standard deviation (See Figure S5 for statistical analysis of C). Sample sizes: WT day 1, n = 53; *dos-3(0)* day 1, n = 27, *daf-2(rf)* day 1, n = 60; *dos-3(0) daf-2(rf)* day 1, n = 39; WT day 7, n = 68; *dos-3(0)* day 7, n = 24, *daf-2(rf)* day 7, n = 30; *dos-3(0) daf-2(rf)* day 7, n = 31.

OLLAS::SYGL-1 staining in day 1 adults raised at the permissive temperature revealed that *glp-1(ts-lf)* and *lag-2(ts-lf)* alleles caused ∼4 cd and ∼6 cd reductions in the length of the OLLAS::SYGL-1 domain compared to control animals, respectively. In contrast, *apx-1(ts-lf)* did not significantly change the length of the OLLAS::SYGL-1 domain compared to controls in this condition. These data suggest that the *glp-1(ts-lf)* and *lag-2(ts-lf)* alleles are weakly hypomorphic at the permissive temperature, whereas *apx-1(ts-lf)* may retain most of its activity or has an inconsequential effect on the germline stem cells in this condition. Inactivating the Notch receptor with *glp-1(ts-lf)* at the restrictive temperature resulted in a complete loss of OLLAS::SYGL-1 expressing cells in the germline. Removal of LAG-2 activity resulted in ∼6 cd reduction in the length of OLLAS::SYGL-1 region compared to controls under the same temperature regimen. Depleting APX-1 activity by this same strategy did not significantly change the length of the OLLAS::SYGL-1 region, but the average length was ∼2 cd lower relative to controls (Fig. 6B). The length of the progenitor zone followed a largely similar trend to the length of the OLLAS::SYGL-1 domain (Fig. 6C). We noted that a fraction of germlines with *lag-2(ts-lf)* lacked WAPL-1 staining of progenitor zone, indicating that they were germline proliferation defective (Glp). The *glp-1(ts-lf)* allele was 0% Glp at the permissive temperature and fully penetrant at the restrictive temperature, consistent with previous reports of removing GLP-1 activity in adults by this strategy (Fox and Schedl, 2015). We found that *lag-2(ts-lf)* was ∼20% Glp at the permissive temperature and increased to ∼25% at the restrictive temperature. *apx-1(ts-lf)* displayed negligible frequencies of Glp in comparison (Fig. 6D). These data suggest that Notch ligand, LAG-2, and receptor, GLP-1, are necessary for sustaining stem cells in the adult germline, whereas APX-1 activity may only make a partial contribution to overall Notch signaling strength in the germline. The incomplete Glp penetrance of *lag-2(ts-lf)* at the restrictive temperature may indicate that LAG-2 remains partially functional in this condition or that other *C. elegans* Notch ligands are redundant and sufficient to maintain the germline stem cells.

### DOS-3 may promote Notch pathway activity during aging with reduced insulin/IGF signaling

Recent evidence suggests that a non-canonical Notch ligand, DOS-3, produced in the proximal somatic gonad may maintain germline stem cells during aging. A null deletion *(0)* of *dos-3* suppressed the sustained germline stem cell number observed in self-fertile adult day 7 mutants with a reduction-of-function *(rf)* allele in the gene encoding the insulin/IGF receptor, *daf-2* (Zhang et al., 2024). This study suggested that reduced DAF-2 activity was upregulating DOS-3 expression and maintaining germline stem cells via Notch signaling. To interrogate the roles of the insulin/IGF receptor and DOS-3 ligand in the decline in Notch signaling during aging, we leveraged smFISH analysis of *sygl-1* introns to directly probe Notch pathway activity in the germline. We reduced insulin/IGF receptor activity with the canonical *daf-2(rf)* allele and removed DOS-3 activity with *dos-3(0)* (Fig. 6E). We examined nascent transcription of *sygl-1* and *let-858* with smFISH probes designed to hybridize with their introns in day 1 and 7 self-fertile adults. We predicted that *dos-3(0) daf-2(rf)* would reduce the amount of nascent *sygl-1* mRNA in day 7 adults compared to *daf-2(rf)* alone, suggesting *dos-3* is necessary for maintaining Notch signaling in the germline with reduced insulin/IGF receptor activity. Removal of DOS-3 activity alone did not significantly change *sygl-1* nascent transcription compared to

WT at adult days 1 or 7. Reducing DAF-2 activity resulted in a nonsignificant elevation in the number of *sygl-1* intron foci per nucleus and percentage of nuclei with *sygl-1* intron foci compared to WT at adult day 7. *dos-3(0) daf-2(rf)* double mutants had ∼50% fewer *sygl-1* intron foci per nucleus compared to WT at adult day 1 and ∼50% fewer at adult day 7 compared to *daf-2(rf)* alone, similar to WT day 7 levels (Fig. 6F). Spatial analysis of the *sygl-1* intron foci and statistical analysis of these data supported that the differences in *sygl-1* nascent transcription between *daf-2(rf)* and *dos-3(0) daf-2(rf)* were significant (Fig. 6G, Fig. S5N). In contrast, nascent transcription of *let-858* was largely unaffected by loss of DAF-2 and/or DOS-3 activity (Fig. S5O-AA). The reduction in *sygl-1* nascent transcription compared to WT at adult day 1 observed with *dos-3(0) daf-2(rf)*, suggests these genes may act synergistically to promote Notch pathway activity in the germline of young adults. Removal of DOS-3 and DAF-2 activities together suppressing the extended *sygl-1* nascent transcription in day 7 adults with reduced DAF-2 activity alone supports the model that the insulin/IGF pathway is repressing Notch pathway activity in the germline through the DOS-3 ligand. These data are in line with the SYGL-1 protein expression analysis of *dos-3(0) daf-2(rf)* from Zhang et al., indicating that DOS-3 is necessary to maintain stem cells in the germline in the context of reduced insulin/IGF signaling during aging, but not in a WT background.

In addition to the insulin/IGF pathway regulation of germline stem cell aging, *daf-2* receptor mutants also display enhanced progeny production later in life (Hughes et al., 2007; Kocsisova et al., 2025). To examine whether this extended fertility operates through DOS-3, we measured self-fertile progeny production in WT animals and animals with *daf-2(rf)* and *dos-3(0) daf-2(rf)*. However, we observed increased progeny production later in life with both *daf-2(rf)* and *dos-3(0) daf-2(rf)* compared to WT, suggesting DAF-2’s suppression of late-life progeny production is not regulated by DOS-3 acting on the germline stem cells (Fig. S6). These data imply that the insulin/IGF pathway regulation of germline stem cell aging is genetically separable from its regulation of progeny production.

### Gain of Notch receptor activity is sufficient to prevent the age-related loss of germline stem cells

Since components of the core Notch pathway were required to maintain stem cells in the adult germline, we next asked whether increasing GLP-1 receptor activity is sufficient to delay their age-related loss. To this end, we utilized a weak temperature-sensitive gain-of-function *(ts-gf)* allele of *glp-1* to increase Notch receptor activity in germline stem cells (Fig. 7A) (Pepper, Killian, et al., 2003; Pepper, Lo, et al., 2003). We maintained control animals and animals with *glp-1(ts-gf)* at permissive temperature (15°C) and stained their germlines with antibodies to detect OLLAS::SYGL-1 and WAPL-1 at adult days 1, 3, and 5 (Fig. 7B). If reduced Notch receptor activity is a cause of the age-related decline in germline stem cells, then we predicted that increasing its activity with *glp-1(ts-gf)* would be sufficient to extend the lengths of the OLLAS::SYGL-1 domain and progenitor zone during aging. We observed a ∼2-fold increase in the length of the OLLAS::SYGL-1 domain and the progenitor zone compared to controls at all timepoints analyzed (Fig. 7C,D). Strikingly, germlines with *glp-1(ts-gf)* did not display an age-related reduction in the extent of OLLAS::SYGL-1 or the progenitor zone with increasing age (Fig. S7B,C). Moreover, we noted that ∼33% of day 5 adults with *glp-1(ts-lf)* displayed ectopic staining of OLLAS::SYGL-1 and WAPL-1 proximally from where meiotic entry had occurred.

**Figure 7.**
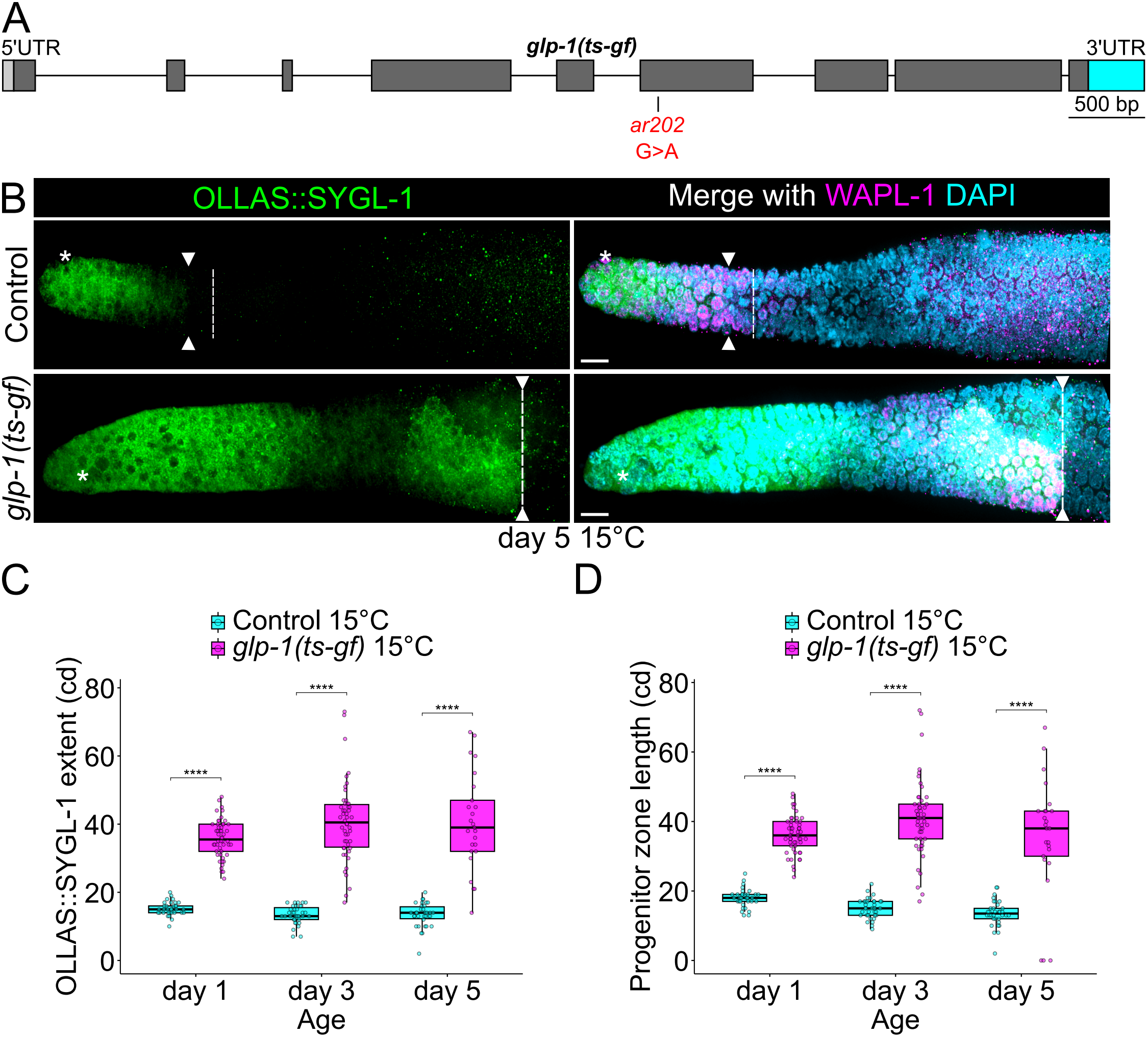
Gain of Notch receptor activity is sufficient to prevent the age-related loss of germline stem cells. (A) A graphical representation of the *glp-1(ts-gf)* allele used in this study. *glp-1(ts-gf)* is the *ar202* allele containing a G to A substitution in exon 6 causing a weak temperature-sensitive gain-of-function. Animals with OLLAS::*sygl-1* or OLLAS::*sygl-1*; *glp-1(ts-gf)* were dissected and stained with anti-OLLAS and anti-WAPL-1 antibodies at adult days 1, 3, and 5 at 15°C. (B) Representative distal germline staining of OLLAS::SYGL-1 and WAPL-1 day 5 control and *glp-1(ts-gf)* adults. Arrowheads indicate the proximal extent of OLLAS::SYGL-1, dashed lines indicate the proximal boundary of the progenitor zone, and asterisks indicate the position of the distal tip cell (DTC) nucleus. Scale bars = 10 μm. (B,C) The extent of the OLLAS::SYGL-1 stained region (B) and the progenitor zone length (C) quantified in cell diameters (cd) from the distal end. Data points are individual gonads, boxes represent median and interquartile range, whiskers represent full range of data excluding outliers. Kruskal-Wallis (KW) and Dunn post-hoc tests (****P<0.0001). Sample sizes: Control day 1, n = 33; *glp-1(ts-gf)* day 1, n = 50; Control day 3, n = 35; *glp-1(ts-gf)* day 3, n = 51; Control day 5, n = 34; *glp-1(ts-gf)* day 5, n = 37.

These gonads appeared to have ectopic germline proliferation, indicative of germline tumor development. Therefore, gonads displaying this ectopic proliferation were excluded from OLLAS::SYGL-1 and WAPL-1 protein staining analysis (Fig. S7D,E). We next examined whether *glp-1(ts-gf)* is sufficient to extend mated progeny production. However, *glp-1(ts-gf)* resulted in a significant reduction in progeny production later in life, likely due to the tumorous germline development we observed with increasing age (Fig S7F,G). Collectively, these results support the model that Notch receptor activity in germline stem cells is reduced with increasing age and increasing this activity is sufficient to prevent the age-related decline in stem cells.

### Notch ligand LAG-2 levels are stably expressed in the distal tip cell during development and aging

Since reduced Notch signaling activity appears to be a cause of reduced in germline stem cells during adult aging, we hypothesized that an age-related decline in Notch ligand levels in the DTC was a control point. To this end, we analyzed the expression levels of LAG-2 and APX-1 in the DTC during development and aging with genetically engineered worm strains harboring 3xV5 epitope tags inserted at the C-terminus of the endogenous loci of either gene (Fig. 8A, Fig. S8E). Moreover, animals with *lag-2*::V5 or *apx-1*::V5 alleles also had an OLLAS::*sygl-1* allele, allowing simultaneous analysis of Notch ligand levels and the effect of Notch signaling activity in the germline. We stained the gonads of L4 larvae and day 1, 3, and 5 adults with antibodies specific for LAG-2::V5 (Fig. 8B) or APX-1::V5 (Fig. S8F) and OLLAS::SYGL-1. We found LAG-2::V5 was highly enriched near the DTC nucleus at all timepoints observed (Fig. 8B). Total protein level quantification of LAG-2::V5 in the DTC indicated that levels were not significantly changed at any of the observed timepoints (Fig. 8C). Importantly, we found that a *daf-7(lf)* allele caused ∼50% reduction in LAG-2::V5 protein abundance in the DTC, similar to what has previously been reported in *daf-7* mutant animals (Koitz et al., 2026; Pekar et al., 2017, Fig. S8C). In contrast, APX-1::V5 was weakly detected in the DTC at all the observed timepoints. This signal was nearly indistinguishable from the high background levels observed in the germline of animals with *apx-1*::V5 or *apx-1(+)* (Fig. S8F). This weak expression suggests that APX-1 may be playing a marginal role in regulating Notch signaling in the germline of L4 larvae and adults. This is consistent with the lack of significant effect on the number of germline stem cells with APX-1 inactivation in adults (Fig. 6B-D). Protein level quantification of OLLAS::SYGL-1 was significantly reduced with increasing age in animals with *lag-2*::V5 or *apx-1*::V5, displaying a pattern similar to our previous results with *lag-2(+) apx-1(+)* (Fig. 2, Fig. S9). These data do not support the hypothesis that total LAG-2 ligand abundance in the DTC regulates the age-related reduction Notch pathway strength in germline stem cells. Instead, control points downstream of, parallel to, or more nuanced than total DTC LAG-2 abundance may be responsible for this decline.

**Figure 8.**
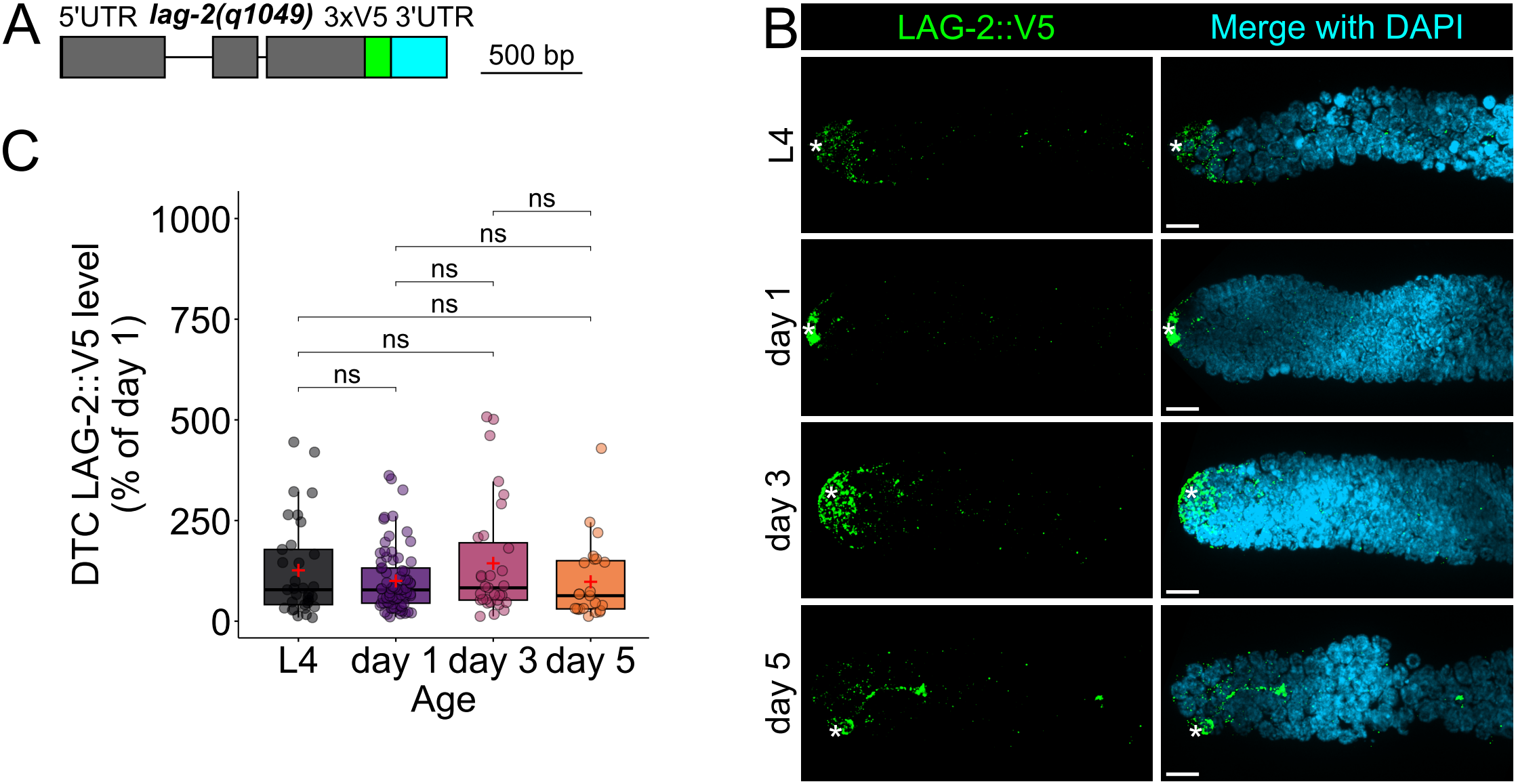
LAG-2 expression level during development and aging. (A) Graphical representations of the *lag-2(q1049)* allele used in this study. *q1049* contains a 3xV5 epitope tag inserted at the 3’ end of the endogenous *lag-2* gene. Animals with OLLAS::*sygl-1*; *lag-2*::V5 or *sygl-1(+)*; *lag-2(+)* were dissected and stained with anti-OLLAS and anti-V5 antibodies. (B) Representative distal tip cell (DTC) staining of LAG-2::V5 in L4 larvae and day 1, 3, and 5 adults. Asterisks indicate the position of the DTC nucleus. Scale bars = 10 μm. (C) Protein level quantification of LAG-2::V5 in the DTC region of the gonad. Data were normalized to the mean protein level of day 1 adults adjusted to 100%. Data points are individual gonads, crosses indicate the mean, boxes represent median and interquartile range, whiskers represent full range of data excluding outliers. Kruskal-Wallis (KW) and Dunn post-hoc tests (ns indicates P>0.05). Sample sizes: *lag-2*::V5 L4, n = 33; *lag-2*::V5 day 1, n = 75; *lag-2*::V5 day 3, n = 31; *lag-2*::V5 day 5, n = 23.

## Discussion

### Reduced SYGL-1 expression in germline stem cells is largely controlled by transcription

Here we systematically analyzed the expression of a direct Notch pathway target gene, *sygl-1*, at the nascent mRNA, mature mRNA, and protein levels during aging. Our protein expression analysis was largely in line with Kocsisova et al., (2019; 2025), whereby the number and extent of SYGL-1 expressing cells became progressively reduced during aging (Kocsisova et al., 2025, 2019). Protein level quantification indicated that the reduced expression was primarily found in the proximal end of the SYGL-1 domain. GLD-1 expression levels followed a predicted pattern of increasing expression in this region with age, consistent with it being a directly repressed target of LST-1/SYGL-1/PUF complexes (Brenner and Schedl, 2016; Qiu et al., 2025). Since SYGL-1 expression is more expanded than LST-1 and it is individually sufficient to promote the stem cell fate, high SYGL-1 expression and low GLD-1 expression likely provide the most accurate information about the number of stem cells residing in the germline (Hubbard and Schedl, 2019; Shin et al., 2017). The age-related changes in SYGL-1 and GLD-1 expression levels we observed here are consistent with the model that the number of stem cells in the germline is reduced with age.

Our analysis of nascently transcribed *sygl-1* mRNA indicates that the transcriptional synthesis of *sygl-1* is reduced during aging. Our results are in contrast with a recent study of nascent *sygl-1* expression during aging using an identical assay to us. In this study, the authors found modest reductions in nascent *sygl-1* mRNA levels between adult days 1-4, suggesting transcriptional control has minimal contributions to the stem cell decline (Urman et al., 2024). Indeed, we did not observe a significant reduction in nascent *sygl-1* levels on adult day 3, consistent with the previous study’s findings. However, unlike our study, Urman et al. conducted analysis up to adult day 4 in self-fertile animals, but we analyzed mated animals up to adult day 5. Since mating provides the germline with essentially limitless sperm, this seems to accelerate much of its age-related deterioration or hermaphrodites that have exhausted self-sperm preserve germline stem cells in partial quiescence for future mating (Kocsisova et al., 2019; Qin and Hubbard, 2015).

Therefore, we may have been more likely to detect the age-related decline in nascent *sygl-1* mRNA at adult day 5 with mating, although self-fertile day 5 adults were not analyzed for comparison with our results. Moreover, analysis of nuclear *sygl-1* mRNA with exon smFISH probes followed a similar reduction to what was seen with the intron probes. Surprisingly, we observed significant reductions in cytoplasmic *sygl-1* mRNA in the distal-most germ cells but also significantly increased mRNA in the proximal regions with age. The increased proximal expression in aged germlines indicates that *sygl-1* cytoplasmic mRNA may not be effectively degraded upon loss of Notch signaling. However, this mRNA is apparently not translated as evidenced by the absence of SYGL-1 protein and strong GLD-1 staining in this region at adult days 3 and 5. Changes in *sygl-1* cytoplasmic mRNA distributions were similar to the recently described loss of GLP-1/Notch activation gradient that occurs in the germline during aging measured with a genetically encoded biosensor (Janse van Vuuren et al., 2025). However, we did not observe nascent *sygl-1* mRNA in this region with intron smFISH probes, indicating that this increased GLP-1 activity is unlikely to promote *sygl-1* transcription. SYGL-1 protein, cytoplasmic mRNA, and nascent nuclear mRNA all displayed strikingly similar patterns of declining expression during aging. Intriguingly, we did not detect a significant reduction in *sygl-1* levels between adult days 1 and 3, although the number of stem cells and progenitors becomes significantly reduced by this age. This may be attributed to the near doubling of cell cycle duration that occurs by adult day 3 (Kocsisova et al., 2019). Together, these results are in line with the model that transcriptional control of *sygl-1* by the core Notch pathway is a primary cause of the age-related loss of stem cells in the germline.

The transition between the final larval molt and adulthood represents the culmination of reproductive development, whereby the animal reaches its peak ability to pass its genetic information to subsequent generations. Here we observed a substantial decline in *sygl-1* expression at both the nascent mRNA and protein levels at the developmental transition between L4 and adult day 1. However, LAG-2 and APX-1 levels in the DTC did not correspond with this change in *sygl-1* expression, suggesting there may be redundant ligands or post-transcriptional regulation of *sygl-1* causing this downregulation at the start of adulthood. This decline in *sygl-1* expression level is unlikely to affect the number of stem cells, however, since the progenitor zone and stem cell pool expand in cell number at the transition to adulthood (Michaelson et al., 2010). One explanation for the lack effect on stem cell number may be increased mitotic proliferation of germline progenitors at the L4-adult transition. This is further evidenced by the lack of change in cell cycle duration when GLP-1 is conditionally inactivated in young adults (Fox and Schedl, 2015). Although our analysis of changes in *sygl-1* expression from the final larval stage to adult day 1 suggests there is a continuous decline in *sygl-1* expression through late larval development and into adult aging, the mechanisms of these declines may be distinct from one another.

The expression levels of the Notch target genes are inversely related to advancing age, but is this decline a cause or consequence of reduced stem cell number? We previously demonstrated that *sygl-1(ee)* was sufficient to maintain stem cell number and activity, while also increasing progeny production of mated hermaphrodites at mid-life (Kocsisova et al., 2025).

Through detailed analysis of *sygl-1* cytoplasmic mRNA by exon probe smFISH, we have shown here that mature *sygl-1* mRNA is expanded further proximally and maintained at a higher level during aging with *sygl-1(ee)*. Together with Kocsisova et al., our results indicate that declining SYGL-1 expression during aging is a cause of the age-related loss of germline stem cells and provides the most direct evidence we have gathered thus far linking the activity of stem cells to reproductive capacity. This conclusion is reinforced by the finding of an independent gain-of-function allele in the zinc finger domain of *lst-1* being similarly sufficient to maintain the number of germline stem cells with age. However, we could not detect a significant change in mated progeny production with *lst-1(ZnF)*, suggesting that reproductive output may be particularly sensitive to the type of mutation introduced. Similar results were observed when measuring reproduction with different alleles in the insulin/IGF pathway, with only *daf-2(e1370)* displaying enhanced late-life progeny production in mated animals (Kocsisova et al., 2025). The lack of change in progeny production with *lst-1(ZnF)* may be attributed to its pleiotropic role as a Notch target gene in the soma (Yoo et al., 2004).

### The core Notch signaling pathway regulates the age-related decline in germline stem cells

Since the age-related decline in SYGL-1 expression appears to be primarily regulated by transcription, we examined the function of upstream components of the Notch pathway, including ligands, LAG-2, APX-1, and DOS-3, and the receptor, GLP-1. Consistent with previous reports of inactivating GLP-1 in adults, we found that its removal caused a fully penetrant Glp phenotype, with all germline progenitors prematurely entering meiosis (Fox and Schedl, 2015; Kodoyianni et al., 1992). We failed to detect any SYGL-1 expressing germ cells with GLP-1 inactivation, indeed indicating that the Notch receptor is required for its expression.

Inactivation of LAG-2 with the temperature-sensitive allele, *q420*, caused a significant reduction in the number of stem cells and a ∼25% penetrant Glp phenotype. However, a similar reduction in stem cells and Glp penetrance was also observed with *lag-2(ts-lf)* at the permissive temperature, suggesting that this allele is hypomorphic under these conditions and may retain some functionality at the restrictive temperature. This may be the case since *lag-2* null mutations cause a fully penetrant early larval lethality phenotype and *lag-2(ts-lf)* is only partially penetrant at the restrictive temperature (Henderson et al., 1994; Lambie and Kimble, 1991).

Regardless of leakiness of *lag-2(ts-lf)*, our results support the hypothesis that LAG-2 is indeed required for effective Notch signaling in germline stem cells in the adult. Whether LAG-2 is the only ligand regulating Notch signaling in germline stem cells or any of the other ligand-like genes found in the *C. elegans* genome are functioning redundantly remains an open question (Chen and Greenwald, 2004).

Inactivation of APX-1 did not significantly change the number of stem cells in the adult germline, suggesting it does not have a prominent role in regulating Notch signaling activity at this stage. In contrast to *lag-2(ts-lf)*, *apx-1(ts-lf)* is likely a strong loss-of-function at the restrictive temperature (Chuang et al., 2025). The weak APX-1 protein expression detected in the DTC between L4 larvae and day 5 adults supports its marginal contributions to Notch signaling.

These results contrast with previous work showing *apx-1* expression detected in the DTC of L4 and adult stage animals by a multicopy array construct and an enhanced Glp penetrance with *lag-2(ts-lf)* treated with *apx-1* RNAi during larval development (Nadarajan et al., 2009).

However, *apx-1* expression may have been enhanced by the introduction of a multicopy reporter in this previous study. A recent single cell RNA sequencing study of the DTC during development indicates that *apx-1* mRNA expresses at relatively low levels in adults (Agarwal et al., 2026). In our study, the 3xV5 tag introduced into the endogenous *apx-1* locus does not display obvious loss-of-function phenotypes suggesting that the function and expression of APX-1::V5 is likely representative of endogenous levels. Additionally, since the function of APX-1 was assessed during larval development previously, it may have a more prominent role in regulating Notch signaling in germline stem cells earlier in development than we studied.

Recent evidence has emerged that a DOS-family secreted Notch ligand called DOS-3 may promote Notch activity in the germline of aged worms with reduced DAF-2 activity (Zhang et al., 2024). Indeed, we and others have found that *daf-2(rf)* increases stem cell number and progeny production later in life (Hughes et al., 2007; Kocsisova et al., 2025; Qin and Hubbard, 2015).

Zhang et al. found that DOS-3 was expressed in the proximal somatic gonad in adult day 7 self-fertile animals with *daf-2(rf)*. Moreover, DOS-3 removal fully suppressed the elevated stem cell number *daf-2(rf)* caused at this age (Zhang et al., 2024). Here we directly assessed DOS-3’s role in *sygl-1* transcription by measuring nascent mRNA levels with intron smFISH probes. We found *dos-3(0) daf-2(rf)* suppressed the increased *sygl-1* transcription of *daf-2(rf)* alone in self-fertile day 7 adult germlines. However, this reduced transcriptional activity does not appear to affect reproduction, since animals with *daf-2(rf)* and *dos-3(0) daf-2(rf)* both displayed elevated self-progeny production in late-life compared to WT. These results indicate that DAF-2’s role in regulating the number of germline stem cells may be unrelated to its role in regulating progeny production. Perhaps another aspect of the germline affected by reduced DAF-2 activity may be attributed to this enhanced fertility, such as the production and/or quality of oocytes produced (Lopez et al., 2013; Luo et al., 2010). Surprisingly, we found that *dos-3(0) daf-2(rf)* also reduced nascent *sygl-1* transcription in day 1 adults, which was not observed with either mutation alone. This result suggests that there is a synergistic relationship between *dos-3* and *daf-2* on *sygl-1* transcription but this does not appear to affect SYGL-1 protein expression (Zhang et al., 2024). *sygl-1* may be differently post-transcriptionally regulated with *dos-3(0) daf-2(rf)* to explain this apparent discordance. Our data largely agree with model put forth by Zhang et al. that DOS-3 is a functional Notch ligand acting on germline stem cells late in life in a reduced insulin/IGF signaling setting. However, DOS-3 does not appear to have a functional role in regulating Notch signaling in a WT background under standard growth conditions. Possible scenarios where DOS-3 may be functioning in a WT background may include low nutrient environments or other stressful conditions (Murphy, 2013).

The seemingly age-related loss of Notch pathway activity in the germline would support the prediction that increasing Notch receptor activity would be sufficient to delay the reduction of germline stem cells. The GLP-1 receptor is particularly sensitive to gain-of-function activity, however, since strong gain-of-function mutations result in failure of stem cells to enter meiosis and tumorous germline development (Berry et al., 1997). Here we took advantage of a weak temperature-sensitive gain-of-function allele of *glp-1*, *ar202*, which has previously been shown to act mildly hypermorphic at permissive temperature in young adults (Hansen et al., 2004a; Anita S.-R. Pepper et al., 2003; Anita S. -R Pepper et al., 2003). Strikingly, we found that the number of stem cells with *glp-1(ts-gf)* was ∼2-fold greater than controls at permissive temperature and remained relatively stable out to adult day 5. However, we also noted a partial penetrance of germlines displaying ectopic proliferation with advancing age, likely leading to tumorous germline formation. Intriguingly, these germlines with ectopic proliferation appeared distinct from the proximal proliferation (Pro) phenotype described previously with *glp-1(ts-gf)* raised at restrictive temperature (Anita S.-R. Pepper et al., 2003; Anita S. -R Pepper et al., 2003). Instead, these germlines resembled the late-onset “Class B” phenotype of prolonged upregulation of GLP-1 activity unique to this particular group of weak gain-of-function alleles (Hubbard and Schedl, 2019; Anita S.-R. Pepper et al., 2003). However, since these tumors appear to become more severe with advancing age, *glp-1(ts-gf)* is likely masking the potential benefit that increasing GLP-1 activity may have on reproduction. This is likely the case since animals with *glp-1(ts-gf)* displayed a reduced mated progeny production later in life compared to WT. Regardless of the apparent tumor formation with *glp-1(ts-gf)*, our data overall support the model that reduced Notch receptor activity is a cause of the age-related decline in germline stem cells.

### Total LAG-2 ligand abundance in the distal tip cell does not change during stem cell aging

Since its seminal discovery as the first empirically documented stem cell niche, the DTC has been the subject of intense study in the regulation of germline development (Hubbard and Schedl, 2019; Kimble and White, 1981). The DTC has complex morphology throughout development and aging, consisting of a cap around the distal tip of the germline during larval development and eventually protruding a network of elongated thread-like processes proximally during adulthood (Byrd et al., 2014; Hall et al., 1999; Tolkin et al., 2024). Recent studies have indicated that the morphology of these DTC processes changes during aging, likely having implications for the age-related decline in germline stem cells (Gupta et al., 2025; Urman et al., 2024). Despite the changes occurring in these proximal regions of DTC, we note that a majority of the endogenous LAG-2 protein signal remains near the DTC nucleus in the cap region of the cell. Moreover, these long DTC processes are unlikely to relay meaningful Notch signaling activity to the germline since we and others observed a vast majority of nascent *sygl-1* mRNA within the first ∼5 cd of the distal end, similar to where endogenous LAG-2 was detected (Lee et al., 2016). Therefore, we believe that the endogenous *lag-2*::V5 reporter provides the most relevant information regarding the DTC’s regulation of Notch signaling activity in germline stem cells. Despite similarities in location to the stem cell region, there are notable differences in the age-related expression patterns we observed in LAG-2 and *sygl-1* during aging. Total LAG-2 protein abundance in the DTC did not change significantly with increasing age. This contrasts with the substantial and widespread decline we observed in nascent *sygl-1* mRNA at adult day 5. Perhaps the expression level of LAG-2 cannot be equated with functionality, since LAG-2 activity could be regulated at a variety of other levels in principle. This may include post-translational processing, efficient trafficking to the plasma membrane, or interactions with co-factors that have yet to be elucidated. Future studies may examine whether partitioning of LAG-2 to membranes contacting the germline stem cells may be a regulatory mechanism during aging. Additionally, evidence demonstrating that increasing LAG-2 expression is sufficient to delay the age-related loss of germline stem cells, would reinforce its regulatory role during aging.

Our results thus far have indicated that cell autonomous changes are sufficient to delay the age-related loss of germline stem cells by increasing the activities of either the Notch receptor, GLP-1, or its effectors, LST-1 and SYGL-1. We note that *sygl-1(ee)*, in particular, is sufficient to extend mated progeny production in mid-life (Kocsisova et al., 2025). Could the same be the case for non-cell autonomous entities in the niche, such as Notch ligand expression in the DTC? Previous work has suggested that overexpression of LAG-2 lacking a transmembrane domain was sufficient to increase the number of germline stem cells, although this also resulted in germline tumor development (Fitzgerald and Greenwald, 1995). Moreover, overexpression of DOS-3 driven by a heat shock promoter resulted in a delay in the loss of germline stem cells during aging, but introduction of heat stress is not ideal for aging and reproductive studies (Zhang et al., 2024). Despite our best efforts, we have yet to successfully construct an overexpression system for the Notch ligand which would allow precise spatial and temporal control, thus minimizing confounding variables of constructs with sustained strong overexpression and stressful conditions. Perhaps recent advances in bipartite or tripartite expression systems would allow for such constructs to succeed (Knoebel et al., 2025; Mao et al., 2019; Monsalve et al., 2019; Wei et al., 2012). Despite this, the overwhelming evidence we have gathered so far strongly support the model that GLP-1/Notch pathway activity becomes downregulated in germline stem cells with advancing age. This may be regulated at the level of ligand expression since LAG-2 expression level has previously been shown to influence germline stem cells under other physiological conditions, such as low nutrient availability and dauer formation (Koitz et al., 2026; Pekar et al., 2017). Alternatively, regulation of Notch signaling may be occurring downstream of ligand expression. Perhaps regulation of GLP-1 by presenilin-dependent cleavage or interactions with transcriptional co-factors are involved in this process (Agarwal et al., 2018; Greenwald, 2013). Therefore, our study supports the model of regulation of Notch pathway activity downstream or parallel of ligand expression level in the niche as a key control point in the regulation of the age-related decline of germline stem cells in *C. elegans*. Such a model is likely broadly applicable in the age-related deterioration of a variety of niche-stem cell systems.

## Materials and Methods

### *C. elegans* strains and maintenance

*C. elegans* strains were cultured at 20°C on 6 cm nematode growth media (NGM) dishes seeded with a lawn of the *E. coli* strain OP50 unless otherwise noted. The wild-type and parent of transgenic, edited, and mutant strains used in this study was Bristol N2 (Brenner, 1974). All adult worm strains were mated in this study to prevent self-sperm depletion over the course of reproductive aging, except for animals studied in Figure 6 E-G, Figure S3 O-R, Figure S4 F,G, Figure S5 B-AA, Figure S6, Figure S7 H,I, and Figure S8C. See Table S1 for a full list of strains used in this study.

Synchronization and matings were carried out as previously described (Kocsisova et al., 2019). For gonad dissection experiments, 30-60 mid-L4 hermaphrodites that had not been starved for at least 3 generations were picked onto fresh NGM+OP50 dishes based on vulva precursor morphology. For experiments where adults were mated, an equal number of CB4855 (‘Mr. Vigorous’) males were picked onto the plates at 1:1 ratio of hermaphrodites:males (Hodgkin and Doniach, 1997). Every 24 h, the hermaphrodites were transferred to fresh NGM+OP50 plates until they reached the desired age for analysis. For progeny production experiments, individual mid-L4 hermaphrodites were picked onto fresh NGM+OP50 plates and matings were carried out by introducing 3 ‘Mr. Vigorous’ males to each plate. Every 24 h, the individual hermaphrodites were transferred to fresh NGM+OP50 plates.

### Progeny production analysis

Synchronization and matings for progeny production experiments were carried out as described in the *C. elegans* strains and maintenance section. After transferring the mother worms to new dishes, progeny were allowed to grow for 2-3 days at room temperature or 15°C and optionally stored at 4°C for up to several days before analysis. The total number of progeny that had grown on each dish were counted by eye on a dissecting microscope. Successful mating was determined by the presence of ∼50% male progeny through mid-life fertility (adult day 5). Self-fertile worms were determined by the absence of male progeny on adult day 2. Mothers which fled onto the wall of the dish or were severely damaged/lost during the experiment were censored from the progeny production curve and excluded from brood size analysis if they produced more than 0 progeny for the two days preceding censorship. Mothers which experienced matricidal hatching were included in the progeny production curves and brood size analysis as to not bias the dataset.

### Dissection and antibody staining

Gonad dissection and antibody staining were performed as previously described with minor modifications (Kocsisova et al., 2019). Animals were washed off the plates with 2 ml phosphate-buffered saline + 0.1% Tween20 (PBSTw) into a dissecting dish (Carolina Biological, 742300) and immobilized with levamisole (final concentration 200 μM). The worms were transferred to a glass slide and dissected with a 25 G 5/8” needle (PrecisionGlide from BD) by cutting at the pharynx and/or at the tail. Dissected gonads were returned to the dissecting dish and fixed in 2 ml 3% paraformaldehyde (PFA) (10 ml 16% PFA, EM Grade, Electron Microscopy Sciences, 15710) for 10 min at room temperature in the dark. Gonads were transferred to a 5 ml glass tube (Pyrex, No. 8060) containing 2 ml PBSTw and then post-fixed with 3 ml 100% methanol (Gold-label from Fisher) at −20°C for 10 min or longer (up to several days).

Gonads were rehydrated by adding 2 ml PBSTw, washed once with 3 ml PBSTw, transferred to 6 x 50 mm glass culture tubes (Kimble Chase, 73500-650), and washed twice more with 600 μl PBSTw. Gonads were blocked in 100 μl 30% goat serum (Gibco, C16210-072) in phosphate-buffered saline (PBS) for 30 min. Gonads were incubated in 100 μl primary antibody diluted 1:100 in 30% goat serum at 4°C for 24 h. Primary antibodies used: rabbit-anti-WAPL-1 (Novus Biologicals, 49300002, Lot G3048-179A02), mouse-anti-MSP (major sperm protein) (Miller et al., 2001), mouse-anti-NOP-1/Fibrillarin (EnCor Biotechnology, MCA-38F3), rat-anti-OLLAS (Novus Biologicals, NBP1-96713), rabbit-anti-GLD-1 (Jones et al., 1996), and mouse-anti-V5 (Bio-rad, MCA1360). Gonads were washed three times with 600 μl PBSTw before incubating in secondary antibody diluted 1:400 in 30% goat serum at 4°C or room temperature for 2-24 h.

Secondary antibodies used: goat-anti-mouse IgG-conjugated Alexa Fluor 488/594/647, goat-anti-rabbit IgG-conjugated Alexa Fluor 488/594/647, and donkey-anti-rat IgG-conjugated Alexa Fluor 647 (Invitrogen). Gonads were washed three times with 600 μl PBSTw before resuspending in 1 drop of Vectashield containing 4′,6-diamidino-2phenylindole dihydrochloride (DAPI) (Vector Laboratories, H-1200) at 4°C or room temperature for 10 min or longer (up to several days). On the day before imaging, gonads were mounted to a 3% agarose pad on a glass slide and covered with a 22 mm × 40 mm #1 cover glass. The slide was allowed to settle overnight at 4°C and was sealed with clear nail polish.

### Single molecule fluorescence *in situ* hybridization

smFISH was carried out as previously described with minor modifications (Lee et al., 2017). Worms were dissected as described in the dissection and antibody staining section. Gonads were fixed in 2 ml of 3.7% PFA at room temperature for 15 min in the dark. Gonads were transferred to a 5 ml glass tube containing 2 ml PBSTw and washed with 3 ml PBSTw. Gonads were permeabilized in 1 ml PBS + 0.1% Triton X-100 at room temperature for 10 min. Gonads were washed twice more with 3 ml PBSTw before resuspending in 1 ml 70% ethanol at 4°C overnight or longer (up to several days). Gonads were rehydrated by adding 2 ml PBSTw before washing in 1 ml PBSTw and transferring to a 1.5 ml microcentrifuge tube. Gonads were washed with 500 μl wash buffer containing 20% Stellaris® RNA FISH Wash Buffer A (LGC BioSearch Technologies, SMF-WA1-60) and 10% OmniPur Formamide (Calbiochem, 4610-100ML).

Gonads were hybridized in 100 μl Stellaris® RNA FISH Hybridization Buffer (LGC BioSearch Technologies, SMF-HB1-10) containing 10% OmniPur Formamide and 50 nM Stellaris® Custom RNA FISH Probe Sets (LGC BioSearch Technologies) at 37°C overnight with rotation. Probe sets used in this study: *sygl-1* intron Quasar 570, *let-858* intron Quasar 670, and *sygl-1* exon Quasar 570 (Lee et al., 2016). 500 μl wash buffer was added to the gonads before washing twice with 500 μl wash buffer at 37°C for 30 min with rotation. Gonads were washed in 500 μl Stellaris® RNA FISH Wash Buffer B (LGC BioSearch Technologies, SMF-WB1-20) before resuspending in 1 drop of Vectashield containing DAPI at 4°C overnight or longer (up to several days). Gonads were mounted to slides as described in the dissection and antibody staining section.

### Confocal image acquisition

Images were captured using a Zeiss Plan Apo 63×1.4 oil-immersion objective lens on a PerkinElmer Ultraview Vox spinning disk confocal system on a Zeiss Observer Z1 microscope using Volocity software. For antibody staining experiments, gonad images were acquired at ∼15 μm depth with a 1 μm step-size between z-planes. For *sygl-1* intron and *let-858* intron smFISH experiments, gonad images were acquired at ∼20 μm depth with a 0.6 or 0.7 μm step-size between z-planes. For *sygl-1* exon smFISH experiments, gonad images were acquired at ∼20 μm depth with a 0.4 μm step-size between z-planes. We found that smFISH requires a larger depth to capture the full thickness of gonad due to altered fixation conditions and a smaller z-step to detect all RNA foci. For experiments in which animals were mated, the presence of sperm in the spermatheca was noted for every gonad image based on anti-MSP or DAPI staining. Animals that had depleted their sperm stores were excluded from later analysis. Images were exported as hyperstack .tif files and stitched if applicable for further analysis using a custom Python script in Fiji/ImageJ. Image brightness/contrast was adjusted in ImageJ and applied to all images within the imaging session using a custom Python script.

### SYGL-1 nuclei, LST-1 and SYGL-1 extent, progenitor zone length, and distal tip cell nucleus shift quantification

The number of SYGL-1 positive cells in the distal end of the germline were counted in every z-plane using the ImageJ multipoint tool. Nuclei counted multiple times in different z-planes were removed using a custom Python script and the nuclei positions were exported as .csv files for further analysis with a custom R script.

To count the length of the LST-1 and SYGL-1 positive regions and the progenitor zone, points were added to each cell row along the proximal-distal gonad axis with the ImageJ multipoint tool. The top layer of nuclei closest to the coverslip were analyzed starting at the distal end and ending at the region where LST-1 or SYGL-1 signal could not be distinguished from the background. The proximal end of the progenitor zone was defined as the cell row preceding where less than half the nuclei stained positively for WAPL-1.

A similar approach was used to quantify the shift in the DTC nucleus position by counting the cell rows the DTC nucleus had shifted away from the distal end with the multipoint tool based on strong WAPL-1 or DAPI staining. Gonads with a DTC nucleus shifted at least 5 cd from the distal end were excluded from further analysis since Kocsisova et al. found that a shift beyond this position only occurs sporadically during aging. Cell row counts were exported to .csv files for further analysis using a custom Python script.

### SYGL-1 and GLD-1 protein level quantification

Protein level quantification of OLLAS::SYGL-1 and GLD-1 antibody stained gonads was adapted from previous work (Brenner and Schedl, 2016). To subtract background fluorescence for quantification, worms possessing a *gld-1* null allele (*q485* – referred as *gld-1(0)* in this paper) were used in Figure 2 and WT (N2 strain) animals were used in Figure S8. For Figure S8 quantification, background subtraction was age-matched with control (adult day 1) and experimental samples. Age-matched background subtraction could not be performed for Figure 1 since *gld-1(0)* causes tumorous germline development which could not be analyzed at 3 and 5 days old. However, we did not notice significant changes in background levels between the timepoints in WT worms analyzed in Figure S8. To distinguish between control and experimental samples, one group was incubated in a primary antibody marker. Anti-NOP-1 was used as a marker in Figure 1, and anti-WAPL-1 was used as a marker in Figure S8. Background, control, and experimental samples were then combined prior to secondary antibody incubation. All gonad images were acquired in a single session for each slide to minimize variability.

The cell rows of proximal-distal axis were counted with the ImageJ multipoint tool. A custom Python script was used to draw a 75 pixel wide line through the points and gather average maximum pixel intensity of all z-planes across the line width. Data were exported to .csv files for further analysis with custom R scripts where the average intensity per cd was calculated, gonads were excluded based on sperm presence and DTC nucleus shift criteria, background was subtracted, and intensity levels were normalized to controls. To subtract the background, the mean background intensity for each distance unit was subtracted from the corresponding background intensity values in the control and experimental groups. Within each experimental trial, the intensity values were normalized such that the maximum average intensity of the day 1 control group across the analyzed region was adjusted to 100%.

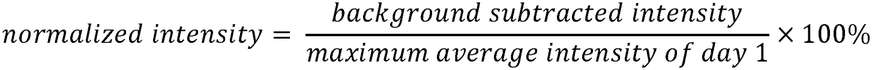

Normalization was then repeated between experimental trials such that the maximum average intensity for the control group was adjusted to 100% for all the data being analyzed.

### LAG-2 protein level quantification

Protein level quantification for LAG-2::V5 was obtained by selecting a 10 cd region of interest of sum intensity z-projections of the distal gonad images with the polygon selections tool in ImageJ. LAG-2::V5 signal was selected in this region by applying an auto threshold using the “MaxEntropy” method in ImageJ. The integrated density of the selected pixels was measured to obtain total LAG-2 protein abundance in the DTC (Fig. S8D). Extreme outliers were removed based on being greater than the third quartile + 3 × the interquartile range or less than the first quartile - 3 × the interquartile range. The values were normalized such that the mean intensity of the day 1 control group was adjusted to 100%, following a similar logic to the SYGL-1 and GLD-1 protein level quantification.

### RNA quantification

To quantify RNA foci of smFISH gonad images, we used a combination of manual and automated approaches. The cell rows of proximal-distal axis were counted with the ImageJ multipoint tool. The positions of the RNA foci were detected using a custom Python program. For intron probe set quantification, the nuclei within the first 10 cd of the distal end of the germline were counted in every z-plane using the multipoint tool. Nuclei counted multiple times in different z-planes were removed using a custom Python script and the nuclei positions were exported as .csv files for further analysis with a custom R script. Samples were excluded following the previously described criteria. The RNA foci were assigned to a nucleus using a nearest neighbor function. Foci with a distance >4 μm from their assigned nucleus were filtered based on an average germ cell nucleus size of ∼4.5 μm. Nearest neighbor analysis was repeated to assign each nucleus to a cell row position. We note that our automated method for detecting RNA foci calls a low level of false positives based on analysis of animals with a *sygl-1(del)* allele (Fig. S3O).

For RNA quantification with the *sygl-1* exon probe set, RNA foci were detected using the same Python program described with the intron probes. Foci were automatically assigned as cytoplasmic or nuclear based on the overlapping intensity of the DAPI channel. Samples were excluded following the previously described criteria. The number of foci per cell row was calculated with a custom R script, only including foci within an 80 pixel distance threshold of the cell row points.

### Statistical analysis

Statistical analyses were performed in R using R Studio. Mean values between groups were compared using the Kruskal-Wallis (KW) rank-sum test with Dunn post-hoc comparisons and Benjamini-Hochberg FDR adjustment of P-values. ns indicates P>0.05, *P<0.05, **P<0.01, ***P<0.001, and ****P<0.0001.

## Acknowledgements

We are grateful to the Wormbase; the *Caenorhabditis* Genetics Center which is funded by the National Institutes of Health Office of Research Infrastructure Programs (P40OD010440) for strains; Judith Kimble, Sarah Crittenden, and Zhao Qin for sharing strains; David Wang for sharing *sygl-1* intron smFISH probes; Ariz Mohammad and Daniel Schneider for technical support; and Jane Hubbard for helpful discussions about this study.

## Authors’ contributions

AMA, KK, and TS designed the study. AMA and SN performed the experiments. AMA analyzed data.

AMA wrote the manuscript.

AMA, KK, and TS revised the manuscript.

All authors read and approved the final manuscript.

## Abbreviations Used

(PBS): Phosphate-Buffered Saline
(PBSTw): Phosphate-Buffered Saline + 0.1% Tween20
(PFA): Paraformaldehyde
(DAPI): 4’,6-Diamidino-2-Phenylindole, Dihydrochloride
(smFISH): Single molecule fluorescence *in situ* hybridization
(DTC): Distal Tip Cell
(UTR): untranslated region
(cd): cell diameters

## References

Agarwal, I., Farnow, C., Jiang, J., Kim, K.S., Leet, D.E., Solomon, R.Z., Hale, V.A., Goutte, C., 2018. HOP-1 presenilin deficiency causes a late-onset notch signaling phenotype that affects adult germline function in caenorhabditis elegans. Genetics 208, 745–762. 10.1534/GENETICS.117.300605/-/DC1

Agarwal, P., Maimon Zielonka, I., Gingold, H., Stolzenbach, V., Anava, S., Antonova, O., Cram, E.J., Rechavi, O., Zaidel-Bar, R., 2026. Stage-specific transcriptomics of a leader cell reveals cell machineries driving collective invasion. J. Cell Biol. 225, e202509224. 10.1083/jcb.202509224

Austin, J., Kimble, J., 1987. glp-1 Is required in the germ line for regulation of the decision between mitosis and meiosis in C. elegans. Cell 51, 589–599. 10.1016/0092-8674(87)90128-0

Berry, L.W., Westlund, B., Schedl, T., 1997. Germ-line tumor formation caused by activation of glp-1, a Caenorhabditis elegans member of the Notch family of receptors. Development 124, 925–936. 10.1242/dev.124.4.925

Boyle, M., Wong, C., Rocha, M., Jones, D.L., 2007. Decline in Self-Renewal Factors Contributes to Aging of the Stem Cell Niche in the Drosophila Testis. Cell Stem Cell 1, 470–478. 10.1016/j.stem.2007.08.002

Brenner, J.L., Schedl, T., 2016. Germline stem cell differentiation entails regional control of cell fate regulator GLD-1 in Caenorhabditis elegans. Genetics 202, 1085–1103. 10.1534/GENETICS.115.185678/-/DC1

Brenner, S., 1974. THE GENETICS OF CAENORHABDITIS ELEGANS. Genetics 77, 71–94. 10.1093/genetics/77.1.71

Byrd, D.T., Knobel, K., Affeldt, K., Crittenden, S.L., Kimble, J., 2014. A DTC Niche Plexus Surrounds the Germline Stem Cell Pool in Caenorhabditis elegans. PLoS ONE 9, e88372. 10.1371/journal.pone.0088372

Chen, J., Mohammad, A., Pazdernik, N., Huang, H., Bowman, B., Tycksen, E., Schedl, T., 2020. GLP-1 Notch—LAG-1 CSL control of the germline stem cell fate is mediated by transcriptional targets lst-1 and sygl-1. PLOS Genet. 16, e1008650. 10.1371/journal.pgen.1008650

Chen, N., Greenwald, I., 2004. The Lateral Signal for LIN-12/Notch in C. elegans Vulval Development Comprises Redundant Secreted and Transmembrane DSL Proteins. Dev. Cell 6, 183–192. 10.1016/S1534-5807(04)00021-8

Chuang, C.-H., Aprison, E.Z., Ruvinsky, I., Bowerman, B., 2025. Distinct requirements for the C. elegans Delta ligand APX-1 in embryonic viability and adult fertility. G3 GenesGenomesGenetics jkaf229. 10.1093/g3journal/jkaf229

Conboy, I.M., Conboy, M.J., Smythe, G.M., Rando, T.A., 2003. Notch-Mediated Restoration of Regenerative Potential to Aged Muscle. Science 302, 1575–1577. 10.1126/science.1087573

Ferdous, A.S., Costa Dos Santos, S.J., Kanzler, C.R., Shin, H., Carrick, B.H., Crittenden, S.L., Wickens, M., Kimble, J., 2023a. The in vivo functional significance of PUF hub partnerships in C. elegans germline stem cells. Development 150, dev201705. 10.1242/dev.201705

Ferdous, A.S., Lynch, T.R., Costa Dos Santos, S.J., Kapadia, D.H., Crittenden, S.L., Kimble, J., 2023b. LST-1 is a bifunctional regulator that feeds back on Notch-dependent transcription to regulate C. elegans germline stem cells. Proc. Natl. Acad. Sci. 120, e2309964120. 10.1073/pnas.2309964120

Fitzgerald, K., Greenwald, I., 1995. Interchangeability of Caenorhabditis elegans DSL proteins and intrinsic signalling activity of their extracellular domains in vivo. Development 121, 4275–4282. 10.1242/dev.121.12.4275

Fox, P.M., Schedl, T., 2015. Analysis of germline stem cell differentiation following loss of GLP-1 notch activity in Caenorhabditis elegans. Genetics 201, 167–184. 10.1534/GENETICS.115.178061/-/DC1

Fox, P.M., Vought, V.E., Hanazawa, M., Lee, M.-H., Maine, E.M., Schedl, T., 2011. Cyclin E and CDK-2 regulate proliferative cell fate and cell cycle progression in the *C. elegans* germline. Development 138, 2223–2234. 10.1242/dev.059535

Francis, R., Barton, M.K., Kimble, J., Schedl, T., 1995. gld-1, a tumor suppressor gene required for oocyte development in Caenorhabditis elegans. Genetics 139, 579–606. 10.1093/genetics/139.2.579

Goodell, M.A., Rando, T.A., 2015. Stem cells and healthy aging. Science 350, 1199–1204. 10.1126/science.aab3388

Greenwald, I., 2013. Notch signaling: genetics and structure. WormBook 1–28. 10.1895/wormbook.1.10.2

Gupta, N., Sinks, M., Hubbard, E.J.A., 2025. Non-autonomy of age-related morphological changes in the C. elegans germline stem cell niche. Development 152, dev204970. 10.1242/dev.204970

Hall, D.H., Winfrey, V.P., Blaeuer, G., Hoffman, L.H., Furuta, T., Rose, K.L., Hobert, O., Greenstein, D., 1999. Ultrastructural Features of the Adult Hermaphrodite Gonad of Caenorhabditis elegans: Relations between the Germ Line and Soma. Dev. Biol. 212, 101–123. 10.1006/dbio.1999.9356

Hansen, D., Hubbard, E.J.A., Schedl, T., 2004a. Multi-pathway control of the proliferation versus meiotic development decision in the Caenorhabditis elegans germline. Dev. Biol. 268, 342–357. 10.1016/j.ydbio.2003.12.023

Hansen, D., Wilson-Berry, L., Dang, T., Schedl, T., 2004b. Control of the proliferation versus meiotic development decision in the *C. elegans* germline through regulation of GLD-1 protein accumulation. Development 131, 93–104. 10.1242/dev.00916

Henderson, S.T., Gao, D., Lambie, E.J., Kimble, J., 1994. lag-2 may encode a signaling ligand for the GLP-1 and LIN-12 receptors of C. elegans. Development 120, 2913–2924. 10.1242/dev.120.10.2913

Hirsh, D., Oppenheim, D., Klass, M., 1976. Development of the reproductive system of Caenorhabditis elegans. Dev. Biol. 49, 200–219. 10.1016/0012-1606(76)90267-0

Hodgkin, J., Doniach, T., 1997. Natural Variation and Copulatory Plug Formation in Caenorhabditis elegans. Genetics 146, 149–164. 10.1093/genetics/146.1.149

Hubbard, E.J.A., Schedl, T., 2019. Biology of the *Caenorhabditis elegans* Germline Stem Cell System. Genetics 213, 1145–1188. 10.1534/genetics.119.300238

Hughes, S.E., Evason, K., Xiong, C., Kornfeld, K., 2007. Genetic and Pharmacological Factors That Influence Reproductive Aging in Nematodes. PLOS Genet. 3, e25. 10.1371/journal.pgen.0030025

Janse van Vuuren, R., Martel, P.-O., Narbonne, P., 2025. Loss of the distal-proximal GLP-1/Notch activation gradient in the aging C. elegans germline. MicroPublication Biol. 10.17912/micropub.biology.001908

Jones, A.R., Francis, R., Schedl, T., 1996. GLD-1, a Cytoplasmic Protein Essential for Oocyte Differentiation, Shows Stage- and Sex-Specific Expression during*Caenorhabditis elegans*Germline Development. Dev. Biol. 180, 165–183. 10.1006/dbio.1996.0293

Jones, A.R., Schedl, T., 1995. Mutations in gld-1, a female germ cell-specific tumor suppressor gene in Caenorhabditis elegans, affect a conserved domain also found in Src-associated protein Sam68. Genes Dev. 9, 1491–1504. 10.1101/gad.9.12.1491

Kadyk, L.C., Kimble, J., 1998. Genetic regulation of entry into meiosis in Caenorhabditis elegans. Development 125, 1803–1813. 10.1242/dev.125.10.1803

Kershner, A.M., Shin, H., Hansen, T.J., Kimble, J., 2014. Discovery of two GLP-1/Notch target genes that account for the role of GLP-1/Notch signaling in stem cell maintenance. Proc. Natl. Acad. Sci. U. S. A. 111, 3739–3744. 10.1073/PNAS.1401861111/-/DCSUPPLEMENTAL

Kimble, J., Hirsh, D., 1979. The postembryonic cell lineages of the hermaphrodite and male gonads in Caenorhabditis elegans. Dev. Biol. 70, 396–417. 10.1016/0012-1606(79)90035-6

Kimble, J.E., White, J.G., 1981. On the control of germ cell development in Caenorhabditis elegans. Dev. Biol. 81, 208–219. 10.1016/0012-1606(81)90284-0

Klass, M.R., 1977. Aging in the nematode Caenorhabditis elegans: Major biological and environmental factors influencing life span. Mech. Ageing Dev. 6, 413–429. 10.1016/0047-6374(77)90043-4

Knoebel, E., Brinck, A., Nonet, M.L., 2025. Parameters that influence bipartite reporter system expression in Caenorhabditis elegans. Genetics 230, iyaf076. 10.1093/genetics/iyaf076

Koch, U., Lehal, R., Radtke, F., 2013. Stem cells living with a Notch. Development 140, 689–704. 10.1242/dev.080614

Kocsisova, Z., Bagatelas, E.D., Santiago-Borges, J., Lei, H.C., Egan, B.M., Mosley, M.C., Anderson, A.M., Schneider, D.L., Schedl, T., Kornfeld, K., 2025. Notch signaling in germ line stem cells controls reproductive aging in Caenorhabditis elegans. PNAS Nexus 4, pgaf220. 10.1093/pnasnexus/pgaf220

Kocsisova, Z., Egan, B.M., Scharf, A., Anderson, X., Pohl, F., Anderson, A., Kornfeld, K., 2026. How to measure, analyze, and interpret age-related changes in *Caenorhabditis elegans*: Lessons for mechanistic and evolutionary theories of aging. Mech. Ageing Dev. 229, 112146. 10.1016/j.mad.2025.112146

Kocsisova, Z., Kornfeld, K., Schedl, T., 2019. Rapid population-wide declines in stem cell number and activity during reproductive aging in C. elegans. Development 146, dev173195. 10.1242/dev.173195

Kodoyianni, V., Maine, E.M., Kimble, J., 1992. Molecular basis of loss-of-function mutations in the glp-1 gene of Caenorhabditis elegans. Mol. Biol. Cell 3, 1199–1213. 10.1091/mbc.3.11.1199

Koitz, F.A., Miller, C.P., Kinney, B., Gordon, K.L., 2026. Pre-dauer starvation rapidly and reversibly reduces niche proliferative signaling to the C. elegans germ line. Development dev.204972. 10.1242/dev.204972

Lambie, E.J., Kimble, J., 1991. Two homologous regulatory genes, lin-12 and glp-1, have overlapping functions. Development 112, 231–240. 10.1242/dev.112.1.231

Lee, C., Seidel, H.S., Lynch, T.R., Sorensen, E.B., Crittenden, S.L., Kimble, J., 2017. Single-molecule RNA Fluorescence in situ Hybridization (smFISH) in Caenorhabditis elegans. Bio-Protoc. 7. 10.21769/BioProtoc.2357

Lee, C., Sorensen, E.B., Lynch, T.R., Kimble, J., 2016. C. elegans GLP-1/Notch activates transcription in a probability gradient across the germline stem cell pool. eLife 5. 10.7554/eLife.18370

Lee, M.-H., Ohmachi, M., Arur, S., Nayak, S., Francis, R., Church, D., Lambie, E., Schedl, T., 2007. Multiple Functions and Dynamic Activation of MPK-1 Extracellular Signal-Regulated Kinase Signaling in Caenorhabditis elegans Germline Development. Genetics 177, 2039–2062. 10.1534/genetics.107.081356

Liu, J., Sato, C., Cerletti, M., Wagers, A., 2010. Chapter Twelve - Notch Signaling in the Regulation of Stem Cell Self-Renewal and Differentiation, in: Kopan, R. (Ed.), Current Topics in Developmental Biology, Notch Signaling. Academic Press, pp. 367–409. 10.1016/S0070-2153(10)92012-7

Lopez, A.L., Chen, J., Joo, H.-J., Drake, M., Shidate, M., Kseib, C., Arur, S., 2013. DAF-2 and ERK Couple Nutrient Availability to Meiotic Progression during *Caenorhabditis elegans* Oogenesis. Dev. Cell 27, 227–240. 10.1016/j.devcel.2013.09.008

López-Otín, C., Blasco, M.A., Partridge, L., Serrano, M., Kroemer, G., 2023. Hallmarks of aging: An expanding universe. Cell 186, 243–278. 10.1016/j.cell.2022.11.001

Luo, S., Kleemann, G.A., Ashraf, J.M., Shaw, W.M., Murphy, C.T., 2010. TGF-β and Insulin Signaling Regulate Reproductive Aging via Oocyte and Germline Quality Maintenance. Cell 143, 299–312. 10.1016/j.cell.2010.09.013

Mao, S., Qi, Y., Zhu, H., Huang, X., Zou, Y., Chi, T., 2019. A Tet/Q Hybrid System for Robust and Versatile Control of Transgene Expression in C. elegans. iScience 11, 224–237. 10.1016/j.isci.2018.12.023

McGovern, M., Voutev, R., Maciejowski, J., Corsi, A.K., Hubbard, E.J.A., 2009. A “latent niche” mechanism for tumor initiation. Proc. Natl. Acad. Sci. 106, 11617–11622. 10.1073/pnas.0903768106

Merritt, C., Rasoloson, D., Ko, D., Seydoux, G., 2008. 3′ UTRs Are the Primary Regulators of Gene Expression in the C. elegans Germline. Curr. Biol. 18, 1476–1482. 10.1016/j.cub.2008.08.013

Michaelson, D., Korta, D.Z., Capua, Y., Hubbard, E.J.A., 2010. Insulin signaling promotes germline proliferation in *C. elegans*. Development 137, 671–680. 10.1242/dev.042523

Miller, M.A., Nguyen, V.Q., Lee, M.-H., Kosinski, M., Schedl, T., Caprioli, R.M., Greenstein, D., 2001. A Sperm Cytoskeletal Protein That Signals Oocyte Meiotic Maturation and Ovulation. Science 291, 2144–2147. 10.1126/science.1057586

Mohammad, A., Broek, K.V., Wang, C., Daryabeigi, A., Jantsch, V., Hansen, D., Schedl, T., 2018. Initiation of Meiotic Development Is Controlled by Three Post-transcriptional Pathways in *Caenorhabditis elegans*. Genetics 209, 1197–1224. 10.1534/genetics.118.300985

Monsalve, G.C., Yamamoto, K.R., Ward, J.D., 2019. A New Tool for Inducible Gene Expression in Caenorhabditis elegans. Genetics 211, 419–430. 10.1534/genetics.118.301705

Murphy, C.T., 2013. Insulin/insulin-like growth factor signaling in C. elegans. WormBook 1–43. 10.1895/wormbook.1.164.1

Nadarajan, S., Govindan, J.A., McGovern, M., Hubbard, E.J.A., Greenstein, D., 2009. MSP and GLP-1/Notch signaling coordinately regulate actomyosin-dependent cytoplasmic streaming and oocyte growth in *C. elegans*. Development 136, 2223–2234. 10.1242/dev.034603

Oh, J., Lee, Y.D., Wagers, A.J., 2014. Stem cell aging: mechanisms, regulators and therapeutic opportunities. Nat. Med. 20, 870–880. 10.1038/nm.3651

Pan, L., Chen, S., Weng, C., Call, G., Zhu, D., Tang, H., Zhang, N., Xie, T., 2007. Stem Cell Aging Is Controlled Both Intrinsically and Extrinsically in the Drosophila Ovary. Cell Stem Cell 1, 458–469. 10.1016/j.stem.2007.09.010

Pekar, O., Ow, M.C., Hui, K.Y., Noyes, M.B., Hall, S.E., Hubbard, E.J.A., 2017. Linking the environment, DAF-7/TGFβ signaling and LAG-2/DSL ligand expression in the germline stem cell niche. Development 144, 2896–2906. 10.1242/dev.147660

Pepper, Anita S.-R., Killian, D.J., Hubbard, E.J.A., 2003. Genetic Analysis of *Caenorhabditis elegans glp-1* Mutants Suggests Receptor Interaction or Competition. Genetics 163, 115–132. 10.1093/genetics/163.1.115

Pepper, Anita S. -R, Lo, T.-W., Killian, D.J., Hall, D.H., Hubbard, E.J.A., 2003. The establishment of Caenorhabditis elegans germline pattern is controlled by overlapping proximal and distal somatic gonad signals. Dev. Biol. 259, 336–350. 10.1016/S0012-1606(03)00203-3

Pickett, C.L., Dietrich, N., Chen, J., Xiong, C., Kornfeld, K., 2013. Mated progeny production is a biomarker of aging in caenorhabditis elegans. G3 Genes Genomes Genet. 3, 2219–2232. 10.1534/G3.113.008664/-/DC1

Qin, Z., Hubbard, E.J.A., 2015. Non-autonomous DAF-16/FOXO activity antagonizes age-related loss of C. elegans germline stem/progenitor cells. Nat. Commun. 6, 7107. 10.1038/ncomms8107

Qiu, C., Crittenden, S.L., Carrick, B.H., Dillard, L.B., Costa Dos Santos, S.J., Dandey, V.P., Dutcher, R.C., Viverette, E.G., Wine, R.N., Woodworth, J., Campbell, Z.T., Wickens, M., Borgnia, M.J., Kimble, J., Hall, T.M.T., 2025. A higher order PUF complex is central to regulation of C. elegans germline stem cells. Nat. Commun. 16, 123. 10.1038/s41467-024-55526-x

Ryu, B.-Y., Orwig, K.E., Oatley, J.M., Avarbock, M.R., Brinster, R.L., 2006. Effects of Aging and Niche Microenvironment on Spermatogonial Stem Cell Self-Renewal. Stem Cells 24, 1505–1511. 10.1634/stemcells.2005-0580

Scharf, A., Pohl, F., Egan, B.M., Kocsisova, Z., Kornfeld, K., 2021. Reproductive Aging in Caenorhabditis elegans: From Molecules to Ecology. Front. Cell Dev. Biol. 9, 2343. 10.3389/fcell.2021.718522

Schultz, M.B., Sinclair, D.A., 2016. When stem cells grow old: phenotypes and mechanisms of stem cell aging. Development 143, 3–14. 10.1242/dev.130633

Shin, H., Haupt, K.A., Kershner, A.M., Kroll-Conner, P., Wickens, M., Kimble, J., 2017. SYGL-1 and LST-1 link niche signaling to PUF RNA repression for stem cell maintenance in Caenorhabditis elegans. PLOS Genet. 13, e1007121. 10.1371/journal.pgen.1007121

Tax, F.E., Yeargers, J.J., Thomas, J.H., 1994. Sequence of C. elegans lag-2 reveals a cell-signalling domain shared with Delta and Serrate of Drosophila. Nature 368, 150–154. 10.1038/368150a0

Tolkin, T., Burnett, J., Hubbard, E.J.A., 2024. A role for organ level dynamics in morphogenesis of the C. elegans hermaphrodite distal tip cell. Development 151, dev203019. 10.1242/dev.203019

Tolkin, T., Hubbard, E.J.A., 2021. Germline Stem and Progenitor Cell Aging in C. elegans. Front. Cell Dev. Biol. 9. 10.3389/fcell.2021.699671

Urman, M.A., John, N.S., Jung, T., Lee, C., 2024. Aging disrupts spatiotemporal regulation of germline stem cells and niche integrity. Biol. Open 13, bio060261. 10.1242/bio.060261

Ward, S., Carrel, J.S., 1979. Fertilization and sperm competition in the nematodeCaenorhabditis elegans. Dev. Biol. 73, 304–321. 10.1016/0012-1606(79)90069-1

Wei, X., Potter, C.J., Luo, L., Shen, K., 2012. Controlling gene expression with the Q repressible binary expression system in Caenorhabditis elegans. Nat. Methods 9, 391–395. 10.1038/nmeth.1929

Yoo, A.S., Bais, C., Greenwald, I., 2004. Crosstalk Between the EGFR and LIN-12/Notch Pathways in C. elegans Vulval Development. Science 303, 663–666. 10.1126/science.1091639

Zhang, X., Ebata, K.T., Robaire, B., Nagano, M.C., 2006. Aging of Male Germ Line Stem Cells in Mice1. Biol. Reprod. 74, 119–124. 10.1095/biolreprod.105.045591

Zhang, Z., Yang, H., Fang, L., Zhao, G., Xiang, J., Zheng, J.C., Qin, Z., 2024. DOS-3 mediates cell-non-autonomous DAF-16/FOXO activity in antagonizing age-related loss of C. elegans germline stem/progenitor cells. Nat. Commun. 15, 4904. 10.1038/s41467-024-49318-6

Zhao, R., Xuan, Y., Li, X., Xi, R., 2008. Age-related changes of germline stem cell activity, niche signaling activity and egg production in Drosophila. Aging Cell 7, 344–354. 10.1111/j.1474-9726.2008.00379.x

