## Supplemental Text for "The age-related decline of germline stem cells in *C. elegans* is regulated by Notch signaling"

**Figure S1. SYGL-1 and GLD-1 protein levels in the germline change significantly during development and aging.** Animals with OLLAS::*sygl-1* or *gld-1(0)* were dissected and stained with anti-OLLAS and anti-GLD-1 antibodies. (A) The percentage of gonads with a distal tip cell (DTC) nucleus shifted at least 5 cell diameters (cd) from the distal end (orange); these gonad arms were excluded from the OLLAS::SYGL-1 and GLD-1 protein staining analysis. The fraction of gonads with a DTC nucleus shifted at least 5 cd increases with adult age. (B-M) Statistical analysis of the data in Figure 2D and E. The -log10(adjusted P) comparing the OLLAS::SYGL-1 (B-G) and GLD-1 (H-M) levels between L4 larvae and adult days 1, 3, and 5 across the first 35 cd of the distal germline. The directionality of change is annotated on the graph. Kruskal-Wallis (KW) and Dunn post-hoc tests (the red dashed lines indicate P = 0.05). -log10(adjusted P-values) greater than the red dashed lines were considered statistically significant. OLLAS::SYGL-1 levels are significantly reduced during aging, whereas GLD-1 levels are significantly elevated. Sample sizes: L4, n = 60; day 1, n = 117; day 3, n = 44; day 5, n = 23; *gld-1(0)* day 1, n = 140.

**Figure S2. *sygl-1* mRNA abundance changes significantly during aging.** WT and *sygl-1(ee)* animals were dissected and hybridized with the *sygl-1* exon probes. (A) The percentage of gonads with a distal tip cell (DTC) nucleus shifted at least 5 cell diameters (cd) from the distal end which were thus excluded from the *sygl-1* exon single molecule fluorescence *in situ* hybridization (smFISH) analysis. Note that the fraction of gonads with a DTC nucleus shifted at least 5 cd increases with age. (B-G,I,K-M,O-Q) The -log10(adjusted P) comparing the number of *sygl-1* exon cytoplasmic (B-D,K-M) and nuclear (E-G,I,O-Q) foci between adult days 1, 3, and 5 in WT (B-G) and *sygl-1(ee)* (K-M,O-Q) or between WT and *sygl-1(ee)* at adult days 1, 3, and 5 (I) across the first 20 cd of the distal germline. The directionality of change is annotated on the graph. Kruskal-Wallis (KW) and Dunn post-hoc tests (the red dashed lines indicate P = 0.05). -log10(adjusted P-values) greater than the red dashed lines were considered statistically significant. (H,J,N) The number of *sygl-1* exon cytoplasmic (J) and nuclear (H,N) foci across the first 20 cd of the distal germline in day 1, 3, and 5 WT (H) and *sygl-1(ee)* (J,N) adults. Lines represent the mean and ribbons are the standard deviation. Note that the number of *sygl-1* exon cytoplasmic and nuclear foci is significantly reduced during aging in WT and *sygl-1(ee)*. Note that the number of *sygl-1* exon nuclear foci is largely not significantly different between WT and *sygl-1(ee)*. Sample sizes: WT day 1, n = 78; *sygl-1(ee)* day 1, n = 94; WT day 3, n = 90; *sygl-1(ee)* day 3, n = 75; WT day 5, n = 21; *sygl-1(ee)* day 5, n = 32.

**Figure S3. Nascent transcription of *sygl-1* is significantly reduced in the germline during development and aging.** WT and *sygl-1(del)* animals were dissected and hybridized with the *sygl-1* and *let-858* intron probes. (A) The percentage of gonads with a distal tip cell (DTC) nucleus shifted at least 5 cell diameters (cd) from the distal end which were thus excluded from the *sygl-1* and *let-858* intron single molecule fluorescence *in situ* hybridization (smFISH) analysis. Note that the fraction of gonads with a DTC nucleus shifted at least 5 cd increases with age. (B-G,I-N,P,R) The -log10(adjusted P) comparing the percentage of nuclei with at least 1 *sygl-1* (B-G,P) or *let-858* (I-N,R) focus between L4 larvae and adult days 1, 3, and 5 (B-G,I-N) or WT and *sygl-1(del)* (P,R) across the first 10 cd of the distal germline. The directionality of change is annotated on the graph. Kruskal-Wallis (KW) and Dunn post-hoc tests (the red dashed lines indicate P = 0.05). -log10(adjusted P-values) greater than the red dashed lines were considered statistically significant. Note that the percentage of nuclei with *sygl-1* and *let-858* intron foci is significantly reduced during aging. (H,O,Q) The percentage of nuclei with at least 1 *sygl-1* (O) or *let-858* (H,Q) intron focus across the first 10 cd of the distal germline in L4 larvae and adult days 1, 3, and 5 (H) or WT and *sygl-1(del)* (O,Q). Lines represent the mean and ribbons are the standard deviation. Note that the percentage of *sygl-1* intron foci is significantly reduced with *sygl-1(del)*. Sample sizes: L4, n = 56; day 1, n = 71; day 3, n = 47; day 5, n = 38; WT, n = 129; *sygl-1(del)*, n = 119.

**Figure S4. *lst-1* gain-of-function is sufficient to delay stem cell aging but not reproductive aging.** Animals with *lst-1*::V5 or *lst-1(ZnF)* were dissected and stained with anti-V5 and anti-WAPL-1 antibodies. (A) The percentage of gonads with a distal tip cell (DTC) nucleus shifted at least 5 cell diameters (cd) from the distal end which were thus excluded from the LST-1::V5 and WAPL-1 protein staining analysis. Note that the fraction of gonads with a DTC nucleus shifted at least 5 cd increases with age. (B,C) The extent of the LST-1::V5 stained region (B) and the progenitor zone length (C) quantified in cell diameters (cd) from the distal end. Note that LST-1::V5 extent declines with *lst-1(ZnF)* and the progenitor zone length declines in controls and *lst-1(ZnF)*. Data points are individual gonads, boxes represent median and interquartile range, whiskers represent full range of data excluding outliers. Kruskal-Wallis (KW) and Dunn post-hoc tests (ns indicates P>0.05, *P<0.05, ****P<0.0001). Sample sizes: Control day 1, n = 46*; lst-1(ZnF)* day 1, n = 61; Control day 3, n = 52; *lst-1(ZnF)* day 3, n = 62; Control day 5, n = 30*; lst-1(ZnF)* day 5, n = 37. (D,F) Mated (D) and self-fertile (F) progeny production on adult days 1-15 in WT and *lst-1(ZnF)* animals. Data points are individual worms and lines represent the mean number of progeny produced. (E,G) The total mated (E) and self-fertile (G) brood sizes for WT and *lst-1(ZnF)* animals. Note that mated progeny production is not significantly different between WT and *lst-1(ZnF)*. Data points are individual worms, boxes represent median and interquartile range, whiskers represent full range of data excluding outliers. Kruskal-Wallis (KW) and Dunn post-hoc tests (ns indicates P>0.05, ***P<0.001). Sample sizes: WT mated, n = 14; *lst-1(ZnF)* mated, n = 9; WT self-fertile, n = 9; *lst-1(ZnF)* self-fertile, n = 9.

**Figure S5. Loss of *dos-3* and *daf-2* significantly change *sygl-1* nascent transcription in the germline.** Control, *glp-1(ts-lf)*, *lag-2(ts-lf)*, and *apx-1(ts-lf)* animals were dissected and stained with anti-OLLAS and anti-WAPL-1 antibodies. WT, *dos-3(0)*, *daf-2(rf)*, and *dos-3(0) daf-2(rf)* animals were dissected and hybridized with *sygl-1* and *let-858* intron probes. (A,B) The percentage of gonads with a distal tip cell (DTC) nucleus shifted at least 5 cell diameters (cd) from the distal end which were thus excluded from the OLLAS::SYGL-1 and WAPL-1 staining analysis (A) or the *sygl-1* and *let-858* intron single molecule fluorescence *in situ* hybridization (smFISH) analysis (B). Note that the fraction of gonads with a DTC nucleus shifted at least 5 cd increases with age. (C-N,P-AA) The -log10(adjusted P) comparing the percentage of nuclei with at least 1 *sygl-1* (C-N) or *let-858* (P-AA) focus between WT, *dos-3(0)*, *daf-2(rf)*, and *dos-3(0) daf-2(rf)* in day 1 (C-H,P-U) and 7 (I-N,V-AA) adults across the first 10 cd of the distal germline. The directionality of change is annotated on the graph. Kruskal-Wallis (KW) and Dunn post-hoc tests (the red dashed lines indicate P = 0.05). -log10(adjusted P-values) greater than the red dashed lines were considered statistically significant. Note that day 1 adults with *dos-3(0) daf-2(rf)* had a significantly reduced percentage of nuclei with *sygl-1* intron foci and day 7 adults with *daf-2(rf)* had a significantly greater percentage of nuclei with *sygl-1* intron foci. (O) The percentage of nuclei with at least 1 *let-858* intron focus across the first 10 cd of the distal germline. Lines represent the mean and ribbons are the standard deviation. Note that the percentage of nuclei with *let-858* intron foci was largely not significantly changed between the genotypes. Sample sizes: Control day 1, n = 44; *glp-1(ts-lf)* day 1, n = 42; *lag-2(ts-lf)* day 1, n = 32; *apx-1(ts-lf)* day 1, n = 42; Control day 3, n = 42; *glp-1(ts-lf)* day 3, n = 38*; lag-2(ts-lf)* day 3, n = 30; *apx-1(ts-lf)* day 3, n = 31; WT day 1, n = 53; *dos-3(0)* day 1, n = 27, *daf-2(rf)* day 1, n = 60; *dos-3(0) daf-2(rf)* day 1, n = 39; WT day 7, n = 68; *dos-3(0)* day 7, n = 24, *daf-2(rf)* day 7, n = 30; *dos-3(0) daf-2(rf)* day 7, n = 31.

**Figure S6. *dos-3* loss-of-function does not suppress extended reproduction of reduced *daf-2* function.** (A) Self-fertile progeny production on adult days 1-11 in WT, *daf-2(rf)*, and *dos-3(0) daf-2(rf)* animals. (B) The total self-fertile brood sizes for WT, *daf-2(rf)*, and *dos-3(0) daf-2(rf)* animals. Note that progeny production later in life is increased in *daf-2(rf)* and *dos-3(0) daf-2(rf)* compared to WT. Data points are individual worms, boxes represent median and interquartile range, whiskers represent full range of data excluding outliers. Kruskal-Wallis (KW) and Dunn post-hoc tests (**P<0.01, ****P<0.0001). Sample sizes: WT, n = 37; *daf-2(rf)*, n = 46; *dos-3(0) daf-2(rf)*, n = 29.

**Figure S7. *glp-1* gain-of-function is sufficient to delay germline stem cell aging but not reproductive aging.** Control and *glp-1(ts-gf)* animals were dissected and stained with anti-OLLAS and anti-WAPL-1 antibodies. (A) The percentage of gonads with a distal tip cell (DTC) nucleus shifted at least 5 cell diameters (cd) from the distal end which were thus excluded from the OLLAS::SYGL-1 and WAPL-1 protein staining analysis. Note that the fraction of gonads with a DTC nucleus shifted at least 5 cd increases with age. (B,C) The extent of the OLLAS::SYGL-1 stained region (B) and the progenitor zone length (C) quantified in cell diameters (cd) from the distal end. Note that the OLLAS::SYGL-1 extent and the progenitor zone length decline in controls but remain relatively stable with *glp-1(ts-gf)*. Data points are individual gonads, boxes represent median and interquartile range, whiskers represent full range of data excluding outliers. Kruskal-Wallis (KW) and Dunn post-hoc tests (ns indicates P>0.05, *P<0.05, ***P<0.001, ****P<0.0001). (D) Representative germline staining of OLLAS::SYGL-1 and WAPL-1 in day 5 adults with *glp-1(ts-gf)* displaying ectopic proliferation. Scale bar = 10 μm. (E) Bars representing the percentage of gonads displaying ectopic proliferation which were thus excluded from the OLLAS::SYGL-1 and WAPL-1 protein staining analysis. Note that the fraction of gonads with ectopic proliferation increases with age with *glp-1(ts-gf)*. Sample sizes: Control day 1, n = 33; *glp-1(ts-gf)* day 1, n = 50; Control day 3, n = 35; *glp-1(ts-gf)* day 3, n = 51; Control day 5, n = 34; *glp-1(ts-gf)* day 5, n = 37. (F,H) Mated (F) and self-fertile (H) progeny production on adult days 1-18 in WT and *glp-1(ts-gf)* animals at 15°C. Data points are individual worms and lines represent the mean number of progeny produced. (G,I) The total mated (G) and self-fertile (I) brood sizes for WT and *glp-1(ts-gf)* animals. Note that mated progeny production is significantly reduced between *glp-1(ts-gf)* and WT. Data points are individual worms, boxes represent median and interquartile range, whiskers represent full range of data excluding outliers. Kruskal-Wallis (KW) and Dunn post-hoc tests (ns indicates P>0.05, ***P<0.001). Sample sizes: WT mated, n = 9; *glp-1(ts-gf)* mated, n = 10; WT self-fertile, n = 6; *glp-1(ts-gf)* self-fertile, n = 7.

**Figure S8. LAG-2 and APX-1 expression in the distal tip cell during development and aging.** Animals carrying OLLAS::*sygl-1*; *lag-2*::V5, OLLAS::*sygl-1*; *apx-1*::V5, or *sygl-1(+)*; *lag-2(+) apx-1(+)* were dissected and stained with anti-OLLAS and anti-V5 antibodies. Animals with *lag-2*::V5 or *daf-7(lf)*; *lag-2*::V5 were dissected and stained with anti-V5 antibody. (A,B) The percentage of gonads with a distal tip cell (DTC) nucleus shifted at least 5 cell diameters (cd) from the distal end which were thus excluded from the LAG-2::V5 (A), APX-1::V5 (B), and OLLAS::SYGL-1 protein staining analysis. Note that the fraction of gonads with a DTC nucleus shifted at least 5 cd increases with age. (C) Protein level quantification of LAG-2::V5 in the DTC region of the gonad. Data were normalized to the mean protein level of controls adjusted to 100%. Data points are individual gonads, crosses indicate the mean, boxes represent median and interquartile range, whiskers represent full range of data excluding outliers. Kruskal-Wallis (KW) and Dunn post-hoc tests (****P<0.0001). Sample sizes: Control, n = 68; *daf-7(lf)*, n = 33. (D) LAG-2::V5 protein level quantification method. A 10 cd region was selected around the distal end of sum intensity z-projections of the gonad images. A pixel intensity threshold was set using the “MaxEntropy” method in imageJ. The integrated density of the selected pixels was normalized such that the mean protein level of day 1 gonads was adjusted to 100%. (E) A graphical representation of the *apx-1(q1148)* allele used in this study. *q1148* contains a 3xV5 epitope tag inserted at the 3’ ends of the endogenous *apx-1* gene. (F) Representative anti-V5 DTC staining of L4 larvae and day 1, 3, and 5 adults with *apx-1*::V5 or *apx-1(+)*. Asterisks indicate the position of the DTC nucleus. Scale bars = 10 μm. LAG-2::V5 sample sizes: *lag-2*::V5 L4, n = 36; *lag-2*::V5 day 1, n = 81; *lag-2*::V5 day 3, n = 31; *lag-2*::V5 day 5, n = 25; WT L4, n = 41; WT day 1, n = 94; WT day 3, n = 34; WT day 5, n = 15. APX-1::V5 sample sizes: *apx-1*::V5 L4, n = 35; *apx-1*::V5 day 1, n = 88; *apx-1*::V5 day 3, n = 20; *apx-1*::V5 day 5, n = 25; WT L4, n = 32; WT day 1, n = 74; WT day 3, n = 33; WT day 5, n = 15.

**Figure S9. SYGL-1 levels are significantly reduced during aging in animals with *lag-2::V5* or *apx-1::V5*.** Animals carrying OLLAS::*sygl-1*; *lag-2*::V5, OLLAS::*sygl-1*; *apx-1*::V5, or *sygl-1(+)*; *lag-2(+) apx-1(+)* were dissected and stained with anti-OLLAS and anti-V5 antibodies. (A,H) Protein level quantification of OLLAS::SYGL-1 across the first 20 cell diameters (cd) of the distal germline in animals with OLLAS::*sygl-1*; *lag-2*::V5 (A) or OLLAS::*sygl-1*; *apx-1*::V5 (H). Lines represent the mean and ribbons are the standard deviation. (B-G,I-N) The -log10(adjusted P) comparing the OLLAS::SYGL-1 levels between L4 larvae and adult days 1, 3, and 5 in animals with OLLAS::*sygl-1*; *lag-2*::V5 (B-G) or OLLAS::*sygl-1*; *apx-1*::V5 (I-N) across the first 20 cd of the distal germline. The directionality of change is annotated on the graph. Kruskal-Wallis (KW) and Dunn post-hoc tests (the red dashed lines indicate P = 0.05). -log10(adjusted P-values) greater than the red dashed lines were considered statistically significant. Note that OLLAS::SYGL-1 levels are significantly reduced during aging. LAG-2::V5 sample sizes: *lag-2*::V5 L4, n = 36; *lag-2*::V5 day 1, n = 81; *lag-2*::V5 day 3, n = 31; *lag-2*::V5 day 5, n = 25; WT L4, n = 41; WT day 1, n = 94; WT day 3, n = 34; WT day 5, n = 15. APX-1::V5 sample sizes: *apx-1*::V5 L4, n = 35; *apx-1*::V5 day 1, n = 88; *apx-1*::V5 day 3, n = 20; *apx-1*::V5 day 5, n = 25; WT L4, n = 32; WT day 1, n = 74; WT day 3, n = 33; WT day 5, n = 15.

**Table S1. *C. elegans* strains used in this study.**

**Table S2 (Related to Fig. 2, Fig. S1). SYGL-1 nuclei.**

**Table S3 (Related to Fig. 2, Fig. S1). SYGL-1 and GLD-1 protein levels.**

**Table S4 (Related to Fig. 3, Fig. S2). *sygl-1* exon smFISH germlines.**

**Table S5 (Related to Fig. 3, Fig. S2). sygl-1 exon smFISH foci.**

**Table S6 (Related to Fig. 4, Fig. S3). *sygl-1* and *let-858* intron smFISH foci per nucleus.**

**Table S7 (Related to Fig. 4, Fig. S3). Percentages of nuclei with *sygl-1* and *let-858* intron smFISH foci.**

**Table S8 (Related to Fig. 5, Fig. S4). *lst-1(ZnF)* germlines.**

**Table S9 (Related to Fig. 6, Fig. S5). *glp-1(ts-lf)*, *lag-2(ts-lf)*, and *apx-1(ts-lf)* germlines.**

**Table S10 (Related to Fig. 6, Fig. S5). *dos-3(0) daf-2(rf) sygl-1* and *let-858* intron smFISH foci per nucleus.**

**Table S11 (Related to Fig. 6, Fig. S5). Percentages of *dos-3(0) daf-2(rf)* nuclei with *sygl-1* and *let-858* intron smFISH foci.**

**Table S12 (Related to Fig. 7, Fig. S7). *glp-1(ts-gf)* germlines.**

**Table S13 (Related to Fig. 8, Fig. S8). DTC LAG-2 protein levels.**

**Table S14 (Related to Fig. S3). Percentages of *sygl-1(del)* nuclei with *sygl-1* and *let-858* intron smFISH foci.**

**Table S15 (Related to Fig. S4). *lst-1(ZnF)* progeny.**

**Table S16 (Related to Fig. S6). *dos-3(0) daf-2(rf)* progeny.**

**Table S17 (Related to Fig. S7). *glp-1(ts-gf)* progeny.**

**Table S18 (Related to Fig. S8). *daf-7(lf)* DTC LAG-2 protein levels.**

**Table S19 (Related to Fig. S9). *lag-2*::V5 SYGL-1 protein levels.**

**Table S20 (Related to Fig. S9). *apx-1*::V5 SYGL-1 protein levels.**
