## Supplementary figures and images for "The age-related decline of germline stem cells in *C. elegans* is regulated by Notch signaling"

### Figure S1

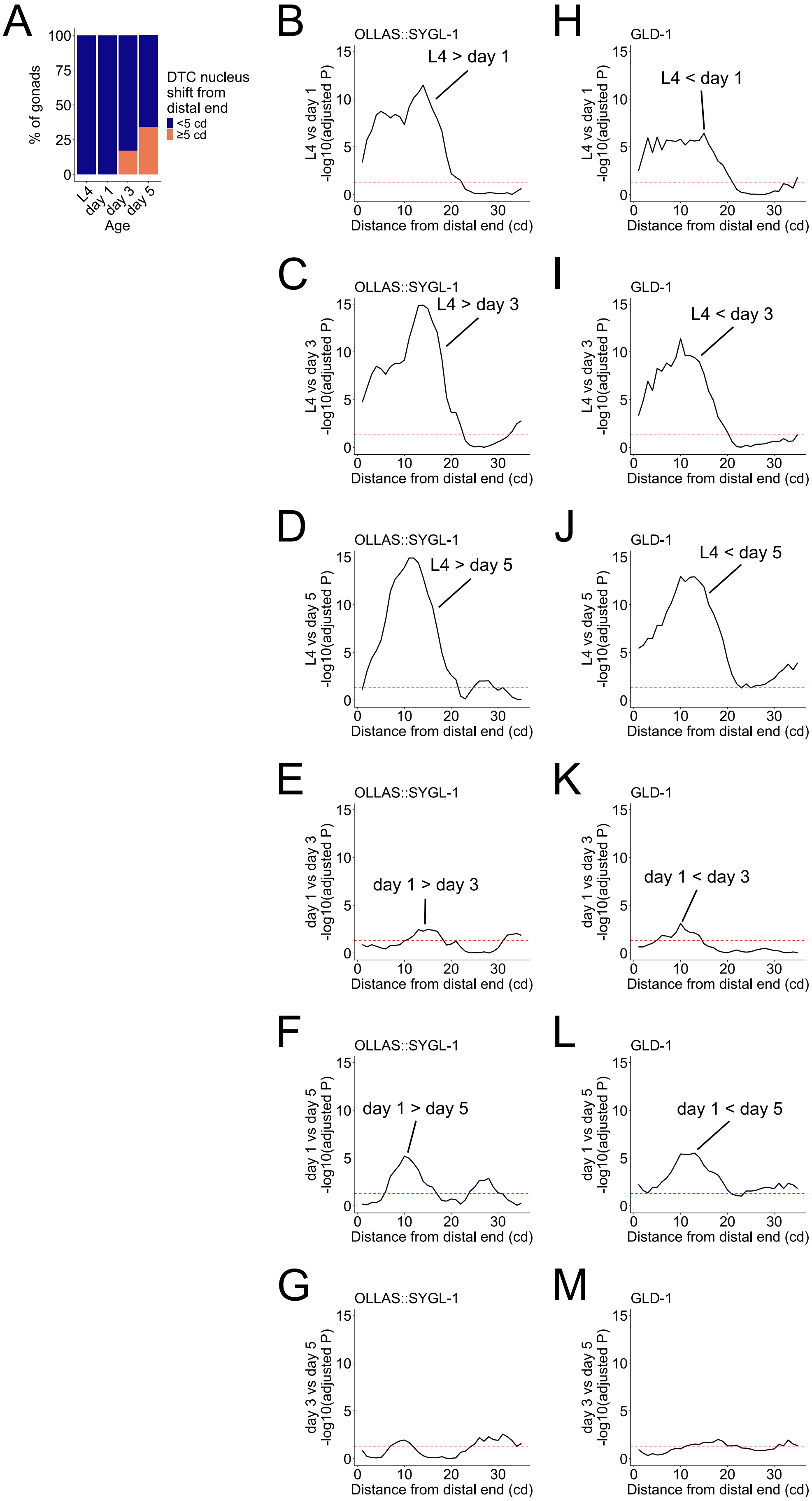

A
% of gonads
100
75
50
25
0
L4
day 1
day 3
day 5
Age
DTC nucleus shift from distal end
<5 cd
≥5 cd

B
OLLAS::SYGL-1
L4 vs day 1
-log10(adjusted P)
15
10
5
0
L4 > day 1
0 10 20 30
Distance from distal end (cd)

H
GLD-1
L4 vs day 1
-log10(adjusted P)
15
10
5
0
L4 < day 1
0 10 20 30
Distance from distal end (cd)

C
OLLAS::SYGL-1
L4 vs day 3
-log10(adjusted P)
15
10
5
0
L4 > day 3
0 10 20 30
Distance from distal end (cd)

I
GLD-1
L4 vs day 3
-log10(adjusted P)
15
10
5
0
L4 < day 3
0 10 20 30
Distance from distal end (cd)

D
OLLAS::SYGL-1
L4 vs day 5
-log10(adjusted P)
15
10
5
0
L4 > day 5
0 10 20 30
Distance from distal end (cd)

J
GLD-1
L4 vs day 5
-log10(adjusted P)
15
10
5
0
L4 < day 5
0 10 20 30
Distance from distal end (cd)

E
OLLAS::SYGL-1
day 1 vs day 3
-log10(adjusted P)
15
10
5
0
day 1 > day 3
0 10 20 30
Distance from distal end (cd)

K
GLD-1
day 1 vs day 3
-log10(adjusted P)
15
10
5
0
day 1 < day 3
0 10 20 30
Distance from distal end (cd)

F
OLLAS::SYGL-1
day 1 vs day 5
-log10(adjusted P)
15
10
5
0
day 1 > day 5
0 10 20 30
Distance from distal end (cd)

L
GLD-1
day 1 vs day 5
-log10(adjusted P)
15
10
5
0
day 1 < day 5
0 10 20 30
Distance from distal end (cd)

G
OLLAS::SYGL-1
day 3 vs day 5
-log10(adjusted P)
15
10
5
0
0 10 20 30
Distance from distal end (cd)

M
GLD-1
day 3 vs day 5
-log10(adjusted P)
15
10
5
0
0 10 20 30
Distance from distal end (cd)


Figure S1

### Figure S2

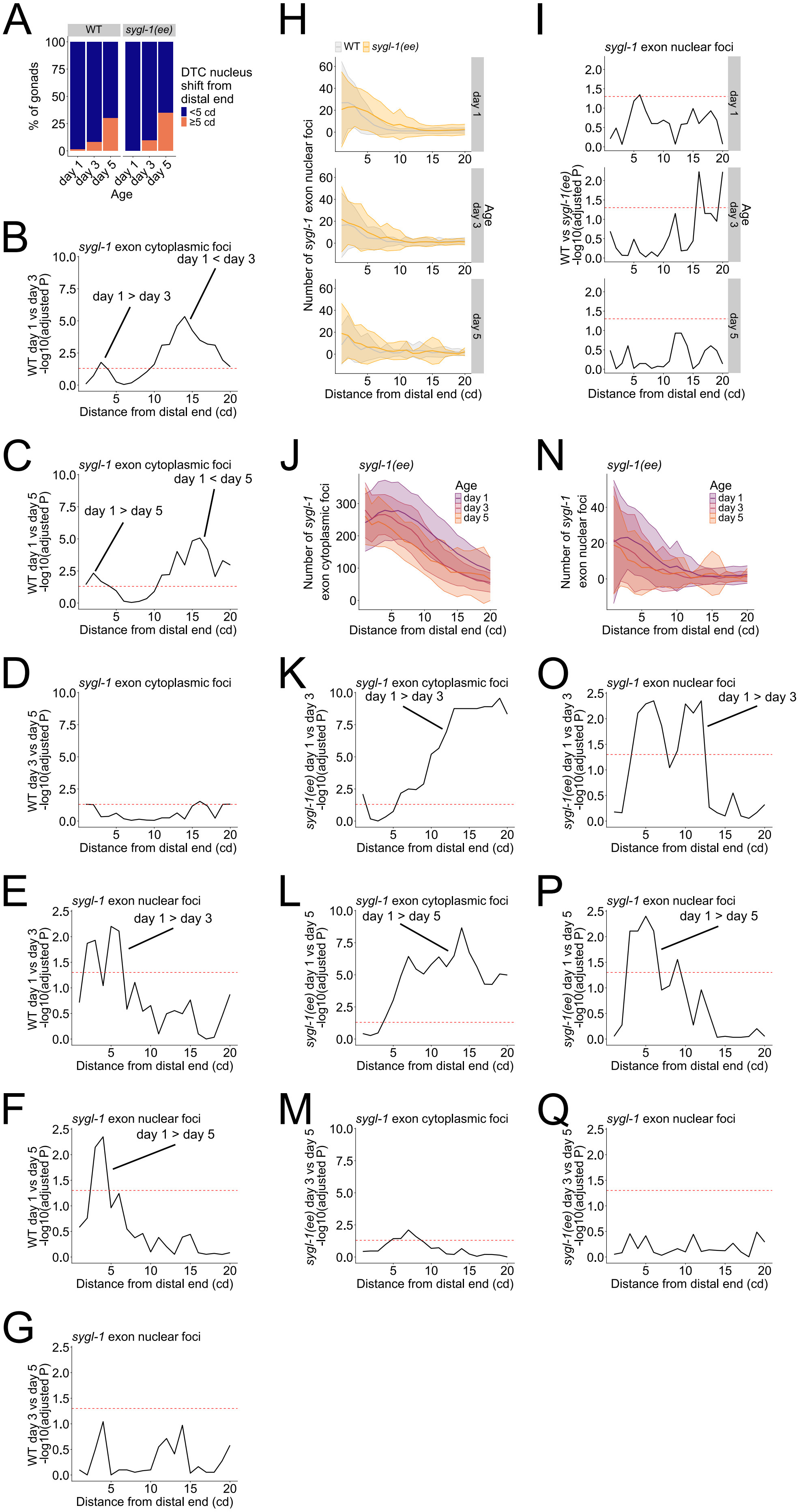

A
WT
sygl-1(ee)
% of gonads
100
75
50
25
0
day 1
day 3
day 5
day 1
day 3
day 5
Age
DTC nucleus shift from distal end
<5 cd
≥5 cd
B
sygl-1 exon cytoplasmic foci
day 1 > day 3
day 1 < day 3
WT day 1 vs day 3
-log10(adjusted P)
10.0
7.5
5.0
2.5
0.0
5 10 15 20
Distance from distal end (cd)
C
sygl-1 exon cytoplasmic foci
day 1 > day 5
day 1 < day 5
WT day 1 vs day 5
-log10(adjusted P)
10.0
7.5
5.0
2.5
0.0
5 10 15 20
Distance from distal end (cd)
D
sygl-1 exon cytoplasmic foci
WT day 3 vs day 5
-log10(adjusted P)
10.0
7.5
5.0
2.5
0.0
5 10 15 20
Distance from distal end (cd)
E
sygl-1 exon nuclear foci
day 1 > day 3
WT day 1 vs day 3
-log10(adjusted P)
2.5
2.0
1.5
1.0
0.5
0.0
5 10 15 20
Distance from distal end (cd)
F
sygl-1 exon nuclear foci
day 1 > day 5
WT day 1 vs day 5
-log10(adjusted P)
2.5
2.0
1.5
1.0
0.5
0.0
5 10 15 20
Distance from distal end (cd)
G
sygl-1 exon nuclear foci
WT day 3 vs day 5
-log10(adjusted P)
2.5
2.0
1.5
1.0
0.5
0.0
5 10 15 20
Distance from distal end (cd)
H
WT
sygl-1(ee)
Number of sygl-1 exon nuclear foci
60
40
20
0
5 10 15 20
day 1
60
40
20
0
5 10 15 20
day 3
60
40
20
0
5 10 15 20
day 5
Age
Distance from distal end (cd)
I
sygl-1 exon nuclear foci
WT vs sygl-1(ee)
-log10(adjusted P)
2.0
1.5
1.0
0.5
0.0
5 10 15 20
day 1
2.0
1.5
1.0
0.5
0.0
5 10 15 20
day 3
2.0
1.5
1.0
0.5
0.0
5 10 15 20
day 5
Age
Distance from distal end (cd)
J
sygl-1(ee)
Number of sygl-1 exon cytoplasmic foci
300
200
100
0
Age
day 1
day 3
day 5
5 10 15 20
Distance from distal end (cd)
K
sygl-1 exon cytoplasmic foci
day 1 > day 3
sygl-1(ee) day 1 vs day 3
-log10(adjusted P)
10.0
7.5
5.0
2.5
0.0
5 10 15 20
Distance from distal end (cd)
L
sygl-1 exon cytoplasmic foci
day 1 > day 5
sygl-1(ee) day 1 vs day 5
-log10(adjusted P)
10.0
7.5
5.0
2.5
0.0
5 10 15 20
Distance from distal end (cd)
M
sygl-1 exon cytoplasmic foci
sygl-1(ee) day 3 vs day 5
-log10(adjusted P)
10.0
7.5
5.0
2.5
0.0
5 10 15 20
Distance from distal end (cd)
N
sygl-1(ee)
Number of sygl-1 exon nuclear foci
40
20
0
Age
day 1
day 3
day 5
5 10 15 20
Distance from distal end (cd)
O
sygl-1 exon nuclear foci
day 1 > day 3
sygl-1(ee) day 1 vs day 3
-log10(adjusted P)
2.5
2.0
1.5
1.0
0.5
0.0
5 10 15 20
Distance from distal end (cd)
P
sygl-1 exon nuclear foci
day 1 > day 5
sygl-1(ee) day 1 vs day 5
-log10(adjusted P)
2.5
2.0
1.5
1.0
0.5
0.0
5 10 15 20
Distance from distal end (cd)
Q
sygl-1 exon nuclear foci
sygl-1(ee) day 3 vs day 5
-log10(adjusted P)
2.5
2.0
1.5
1.0
0.5
0.0
5 10 15 20
Distance from distal end (cd)


Figure S2

### Figure S3

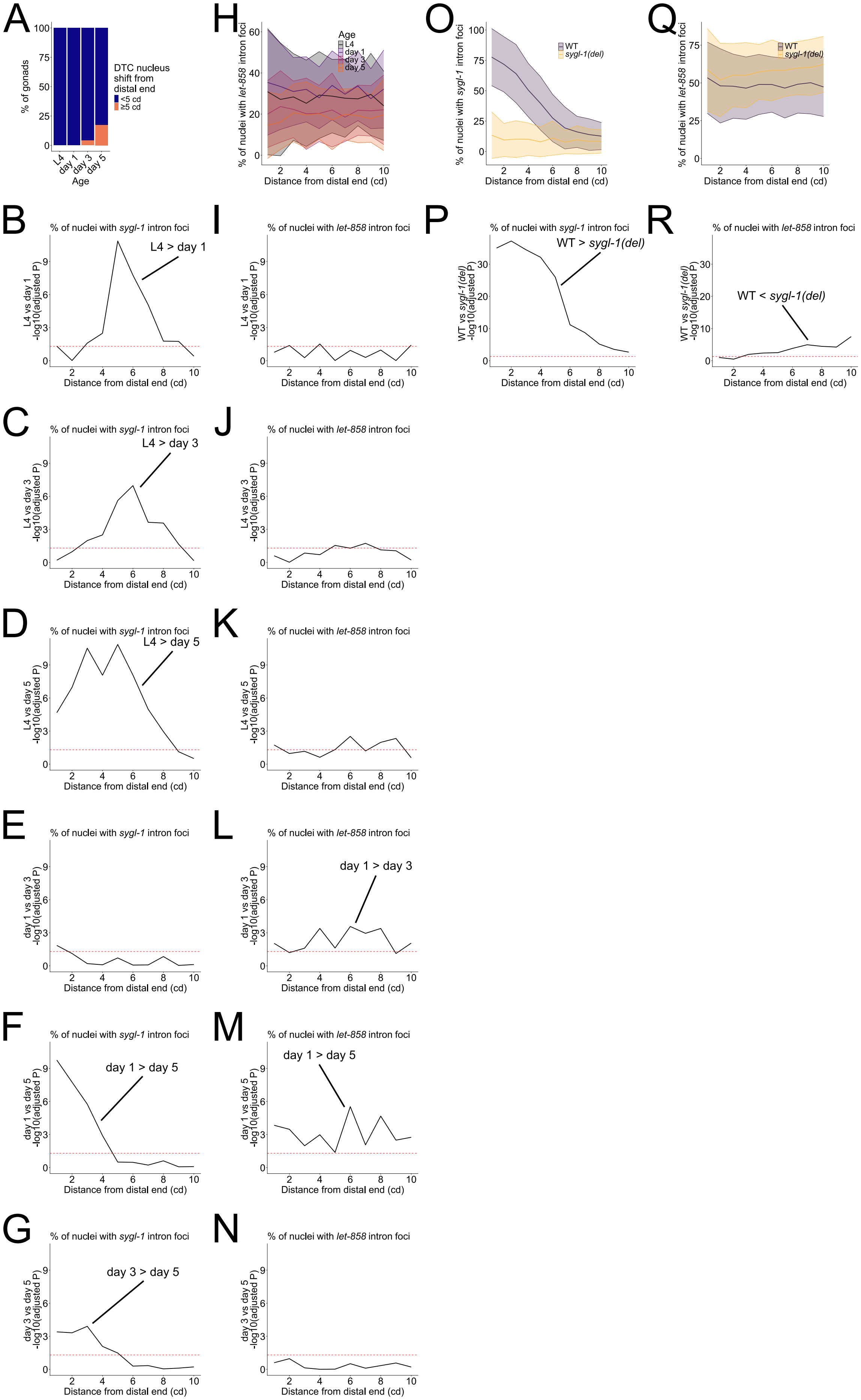

A
% of gonads
100
75
50
25
0
L4
day 1
day 3
day 5
Age
DTC nucleus shift from distal end
<5 cd
≥5 cd

B
% of nuclei with *sygl-1* intron foci
L4 vs day 1
-log10(adjusted P)
9
6
3
0
L4 > day 1
2 4 6 8 10
Distance from distal end (cd)

C
% of nuclei with *sygl-1* intron foci
L4 vs day 3
-log10(adjusted P)
9
6
3
0
L4 > day 3
2 4 6 8 10
Distance from distal end (cd)

D
% of nuclei with *sygl-1* intron foci
L4 vs day 5
-log10(adjusted P)
9
6
3
0
L4 > day 5
2 4 6 8 10
Distance from distal end (cd)

E
% of nuclei with *sygl-1* intron foci
day 1 vs day 3
-log10(adjusted P)
9
6
3
0
2 4 6 8 10
Distance from distal end (cd)

F
% of nuclei with *sygl-1* intron foci
day 1 vs day 5
-log10(adjusted P)
9
6
3
0
day 1 > day 5
2 4 6 8 10
Distance from distal end (cd)

G
% of nuclei with *sygl-1* intron foci
day 3 vs day 5
-log10(adjusted P)
9
6
3
0
day 3 > day 5
2 4 6 8 10
Distance from distal end (cd)

H
% of nuclei with *let-858* intron foci
60
40
20
0
Age
L4
day 1
day 3
day 5
2 4 6 8 10
Distance from distal end (cd)

I
% of nuclei with *let-858* intron foci
L4 vs day 1
-log10(adjusted P)
9
6
3
0
2 4 6 8 10
Distance from distal end (cd)

J
% of nuclei with *let-858* intron foci
L4 vs day 3
-log10(adjusted P)
9
6
3
0
2 4 6 8 10
Distance from distal end (cd)

K
% of nuclei with *let-858* intron foci
L4 vs day 5
-log10(adjusted P)
9
6
3
0
2 4 6 8 10
Distance from distal end (cd)

L
% of nuclei with *let-858* intron foci
day 1 vs day 3
-log10(adjusted P)
9
6
3
0
day 1 > day 3
2 4 6 8 10
Distance from distal end (cd)

M
% of nuclei with *let-858* intron foci
day 1 vs day 5
-log10(adjusted P)
9
6
3
0
day 1 > day 5
2 4 6 8 10
Distance from distal end (cd)

N
% of nuclei with *let-858* intron foci
day 3 vs day 5
-log10(adjusted P)
9
6
3
0
2 4 6 8 10
Distance from distal end (cd)

O
% of nuclei with *sygl-1* intron foci
100
75
50
25
0
WT
*sygl-1(del)*
2 4 6 8 10
Distance from distal end (cd)

P
% of nuclei with *sygl-1* intron foci
WT vs *sygl-1(del)*
-log10(adjusted P)
30
20
10
0
WT > *sygl-1(del)*
2 4 6 8 10
Distance from distal end (cd)

Q
% of nuclei with *let-858* intron foci
75
50
25
0
WT
*sygl-1(del)*
2 4 6 8 10
Distance from distal end (cd)

R
% of nuclei with *let-858* intron foci
WT vs *sygl-1(del)*
-log10(adjusted P)
30
20
10
0
WT < *sygl-1(del)*
2 4 6 8 10
Distance from distal end (cd)


Figure S3

### Figure S4

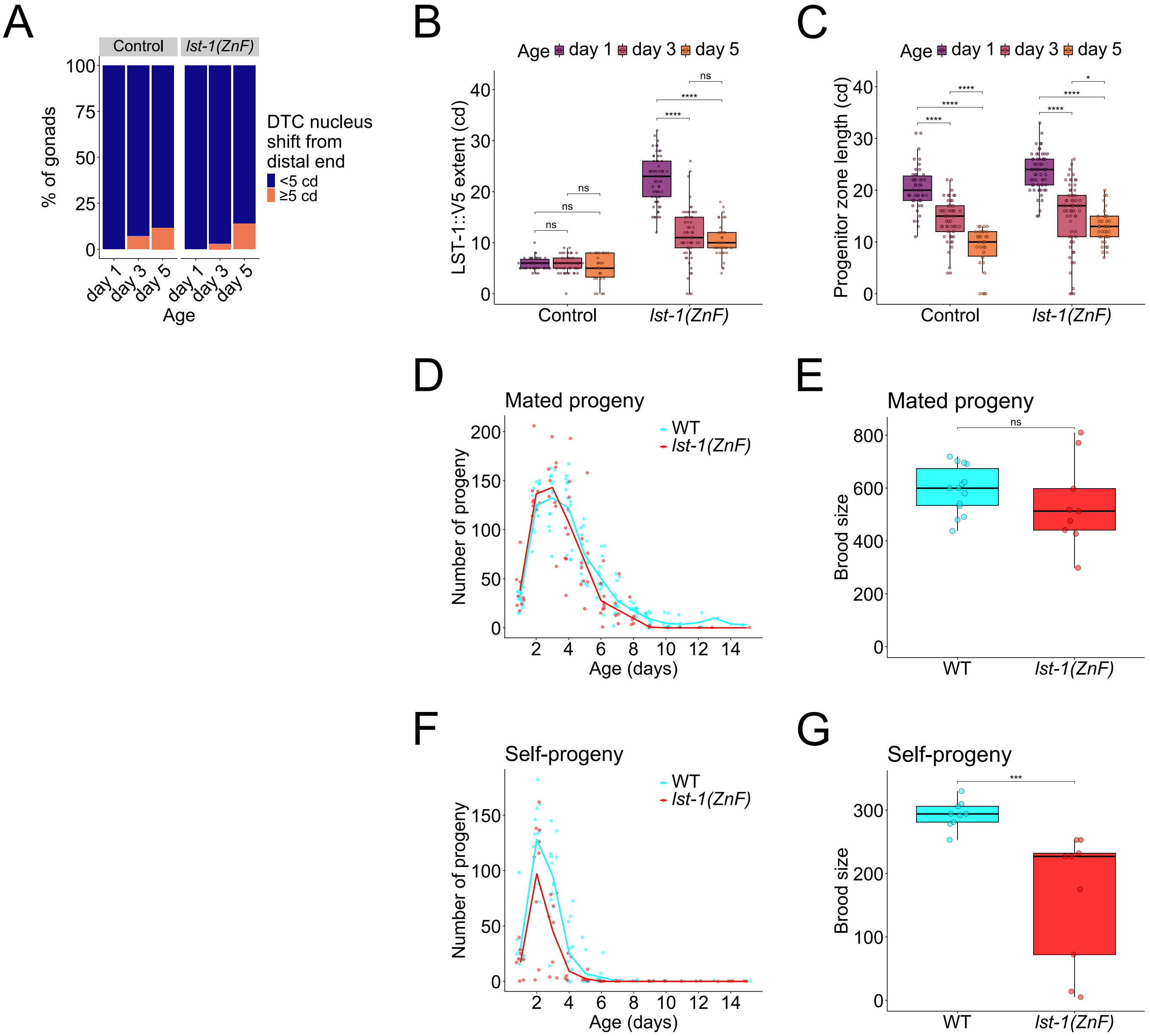


A
Control
lst-1(ZnF)
% of gonads
100
75
50
25
0
day 1
day 3
day 5
day 1
day 3
day 5
Age
DTC nucleus shift from distal end
<5 cd
≥5 cd
B
Age day 1 day 3 day 5
LST-1::V5 extent (cd)
40
30
20
10
0
ns
ns
ns
****
****
ns
Control
lst-1(ZnF)
C
Age day 1 day 3 day 5
Progenitor zone length (cd)
40
30
20
10
0
****
****
****
****
****
*
Control
lst-1(ZnF)
D
Mated progeny
WT
lst-1(ZnF)
Number of progeny
200
150
100
50
0
2 4 6 8 10 12 14
Age (days)
E
Mated progeny
ns
Brood size
800
600
400
200
0
WT
lst-1(ZnF)
F
Self-progeny
WT
lst-1(ZnF)
Number of progeny
150
100
50
0
2 4 6 8 10 12 14
Age (days)
G
Self-progeny
***
Brood size
300
200
100
0
WT
lst-1(ZnF)


Figure S4

### Figure S5

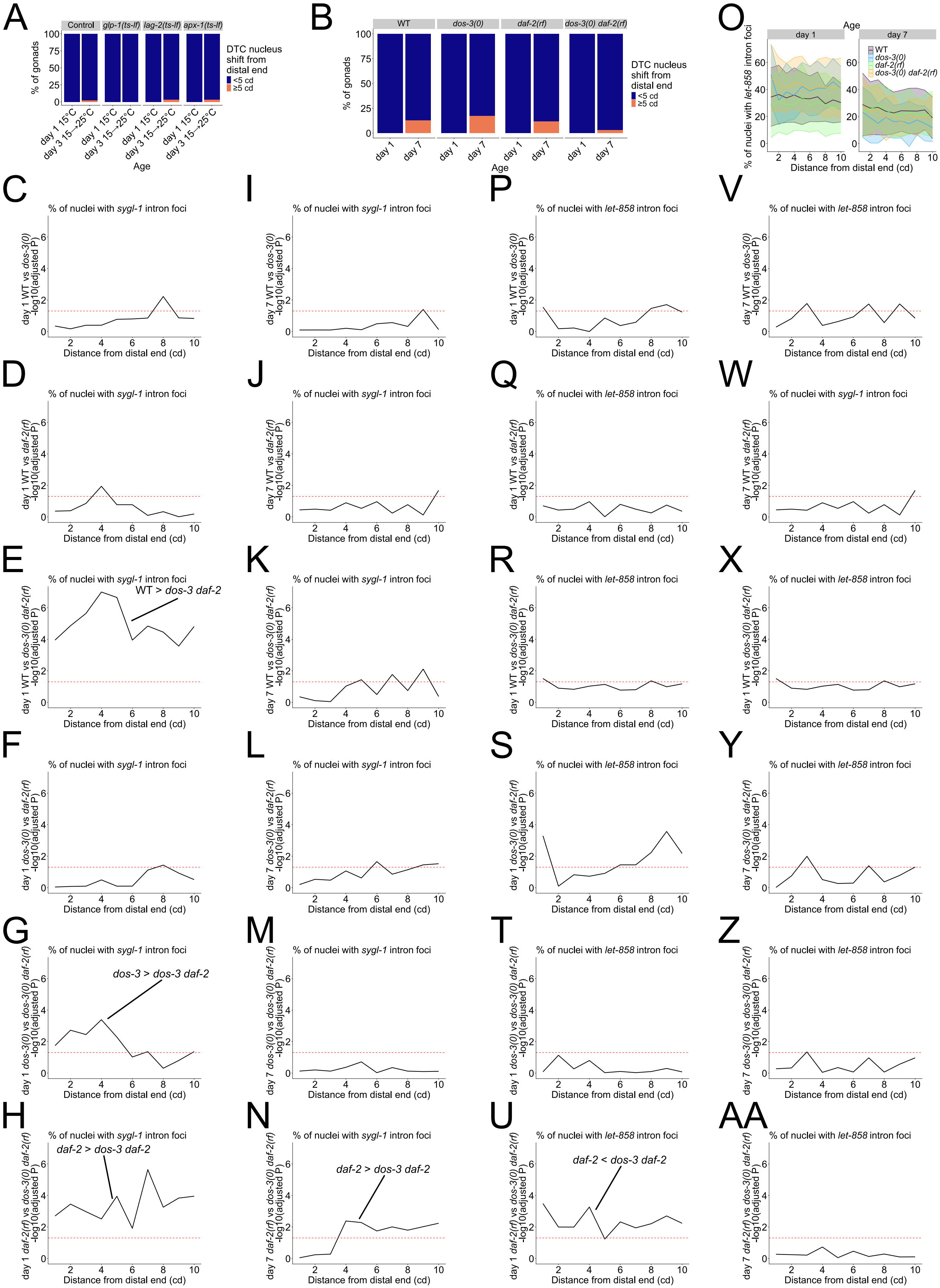

A
Control
*glp-1(ts-lf)*
*lag-2(ts-lf)*
*apx-1(ts-lf)*
% of gonads
100
75
50
25
0
day 1 15°C
day 3 15→25°C
day 1 15°C
day 3 15→25°C
day 1 15°C
day 3 15→25°C
day 1 15°C
day 3 15→25°C
Age
DTC nucleus shift from distal end
<5 cd
≥5 cd

B
WT
*dos-3(0)*
*daf-2(rf)*
*dos-3(0) daf-2(rf)*
% of gonads
100
75
50
25
0
day 1
day 7
day 1
day 7
day 1
day 7
day 1
day 7
Age
DTC nucleus shift from distal end
<5 cd
≥5 cd

C
% of nuclei with *sygl-1* intron foci
day 1 WT vs *dos-3(0)*
-log10(adjusted P)
0 2 4 6
2 4 6 8 10
Distance from distal end (cd)

D
% of nuclei with *sygl-1* intron foci
day 1 WT vs *daf-2(rf)*
-log10(adjusted P)
0 2 4 6
2 4 6 8 10
Distance from distal end (cd)

E
% of nuclei with *sygl-1* intron foci
WT > *dos-3 daf-2*
day 1 WT vs *dos-3(0) daf-2(rf)*
-log10(adjusted P)
0 2 4 6
2 4 6 8 10
Distance from distal end (cd)

F
% of nuclei with *sygl-1* intron foci
day 1 *dos-3(0)* vs *daf-2(rf)*
-log10(adjusted P)
0 2 4 6
2 4 6 8 10
Distance from distal end (cd)

G
% of nuclei with *sygl-1* intron foci
*dos-3* > *dos-3 daf-2*
day 1 *dos-3(0)* vs *dos-3(0) daf-2(rf)*
-log10(adjusted P)
0 2 4 6
2 4 6 8 10
Distance from distal end (cd)

H
% of nuclei with *sygl-1* intron foci
*daf-2* > *dos-3 daf-2*
day 1 *daf-2(rf)* vs *dos-3(0) daf-2(rf)*
-log10(adjusted P)
0 2 4 6
2 4 6 8 10
Distance from distal end (cd)

I
% of nuclei with *sygl-1* intron foci
day 7 WT vs *dos-3(0)*
-log10(adjusted P)
0 2 4 6
2 4 6 8 10
Distance from distal end (cd)

J
% of nuclei with *sygl-1* intron foci
day 7 WT vs *daf-2(rf)*
-log10(adjusted P)
0 2 4 6
2 4 6 8 10
Distance from distal end (cd)

K
% of nuclei with *sygl-1* intron foci
day 7 WT vs *dos-3(0) daf-2(rf)*
-log10(adjusted P)
0 2 4 6
2 4 6 8 10
Distance from distal end (cd)

L
% of nuclei with *sygl-1* intron foci
day 7 *dos-3(0)* vs *daf-2(rf)*
-log10(adjusted P)
0 2 4 6
2 4 6 8 10
Distance from distal end (cd)

M
% of nuclei with *sygl-1* intron foci
day 7 *dos-3(0)* vs *dos-3(0) daf-2(rf)*
-log10(adjusted P)
0 2 4 6
2 4 6 8 10
Distance from distal end (cd)

N
% of nuclei with *sygl-1* intron foci
*daf-2* > *dos-3 daf-2*
day 7 *daf-2(rf)* vs *dos-3(0) daf-2(rf)*
-log10(adjusted P)
0 2 4 6
2 4 6 8 10
Distance from distal end (cd)

O
Age
day 1
day 7
% of nuclei with *let-858* intron foci
0 20 40 60
0 20 40 60
2 4 6 8 10
2 4 6 8 10
Distance from distal end (cd)
WT
*dos-3(0)*
*daf-2(rf)*
*dos-3(0) daf-2(rf)*

P
% of nuclei with *let-858* intron foci
day 1 WT vs *dos-3(0)*
-log10(adjusted P)
0 2 4 6
2 4 6 8 10
Distance from distal end (cd)

Q
% of nuclei with *let-858* intron foci
day 1 WT vs *daf-2(rf)*
-log10(adjusted P)
0 2 4 6
2 4 6 8 10
Distance from distal end (cd)

R
% of nuclei with *let-858* intron foci
day 1 WT vs *dos-3(0) daf-2(rf)*
-log10(adjusted P)
0 2 4 6
2 4 6 8 10
Distance from distal end (cd)

S
% of nuclei with *let-858* intron foci
day 1 *dos-3(0)* vs *daf-2(rf)*
-log10(adjusted P)
0 2 4 6
2 4 6 8 10
Distance from distal end (cd)

T
% of nuclei with *let-858* intron foci
day 1 *dos-3(0)* vs *dos-3(0) daf-2(rf)*
-log10(adjusted P)
0 2 4 6
2 4 6 8 10
Distance from distal end (cd)

U
% of nuclei with *let-858* intron foci
*daf-2* < *dos-3 daf-2*
day 1 *daf-2(rf)* vs *dos-3(0) daf-2(rf)*
-log10(adjusted P)
0 2 4 6
2 4 6 8 10
Distance from distal end (cd)

V
% of nuclei with *let-858* intron foci
day 7 WT vs *dos-3(0)*
-log10(adjusted P)
0 2 4 6
2 4 6 8 10
Distance from distal end (cd)

W
% of nuclei with *sygl-1* intron foci
day 7 WT vs *daf-2(rf)*
-log10(adjusted P)
0 2 4 6
2 4 6 8 10
Distance from distal end (cd)

X
% of nuclei with *let-858* intron foci
day 1 WT vs *dos-3(0) daf-2(rf)*
-log10(adjusted P)
0 2 4 6
2 4 6 8 10
Distance from distal end (cd)

Y
% of nuclei with *let-858* intron foci
day 7 *dos-3(0)* vs *daf-2(rf)*
-log10(adjusted P)
0 2 4 6
2 4 6 8 10
Distance from distal end (cd)

Z
% of nuclei with *let-858* intron foci
day 7 *dos-3(0)* vs *dos-3(0) daf-2(rf)*
-log10(adjusted P)
0 2 4 6
2 4 6 8 10
Distance from distal end (cd)

AA
% of nuclei with *let-858* intron foci
day 7 *daf-2(rf)* vs *dos-3(0) daf-2(rf)*
-log10(adjusted P)
0 2 4 6
2 4 6 8 10
Distance from distal end (cd)


Figure S5

### Figure S6

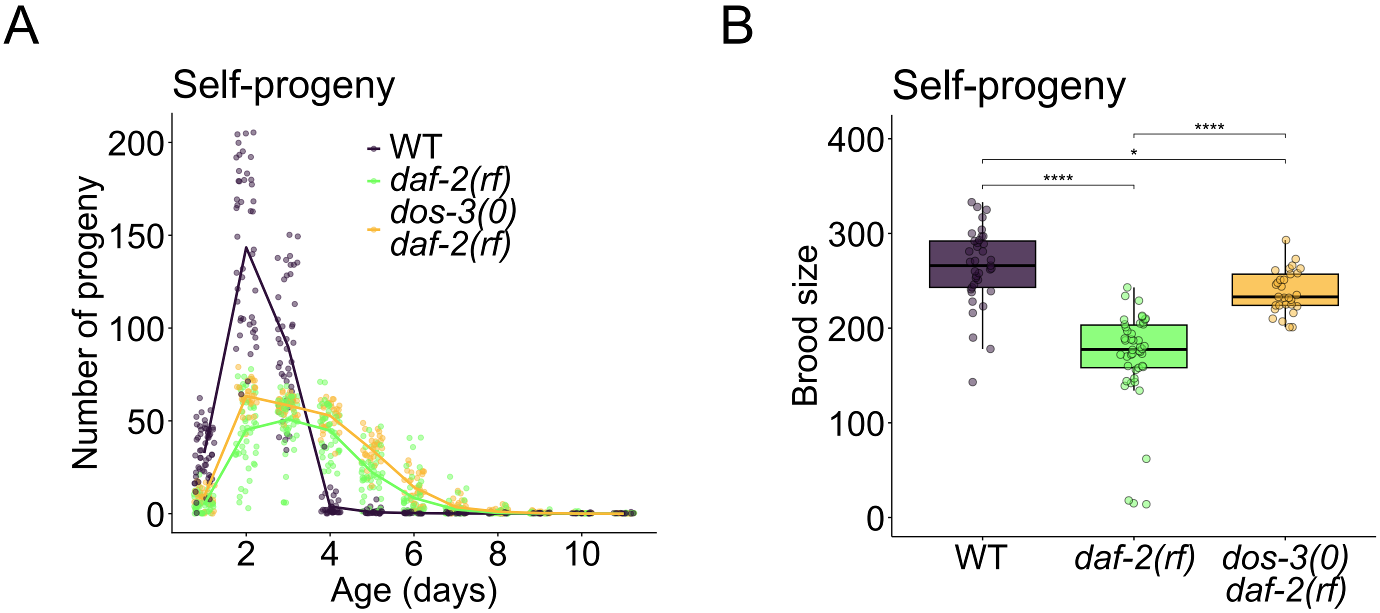

A
Self-progeny
Number of progeny
200
150
100
50
0
2
4
6
8
10
Age (days)
WT
*daf-2(rf)*
*dos-3(0) daf-2(rf)*
B
Self-progeny
Brood size
400
300
200
100
0
****
*
****
WT
*daf-2(rf)*
*dos-3(0) daf-2(rf)*


Figure S6

### Figure S7

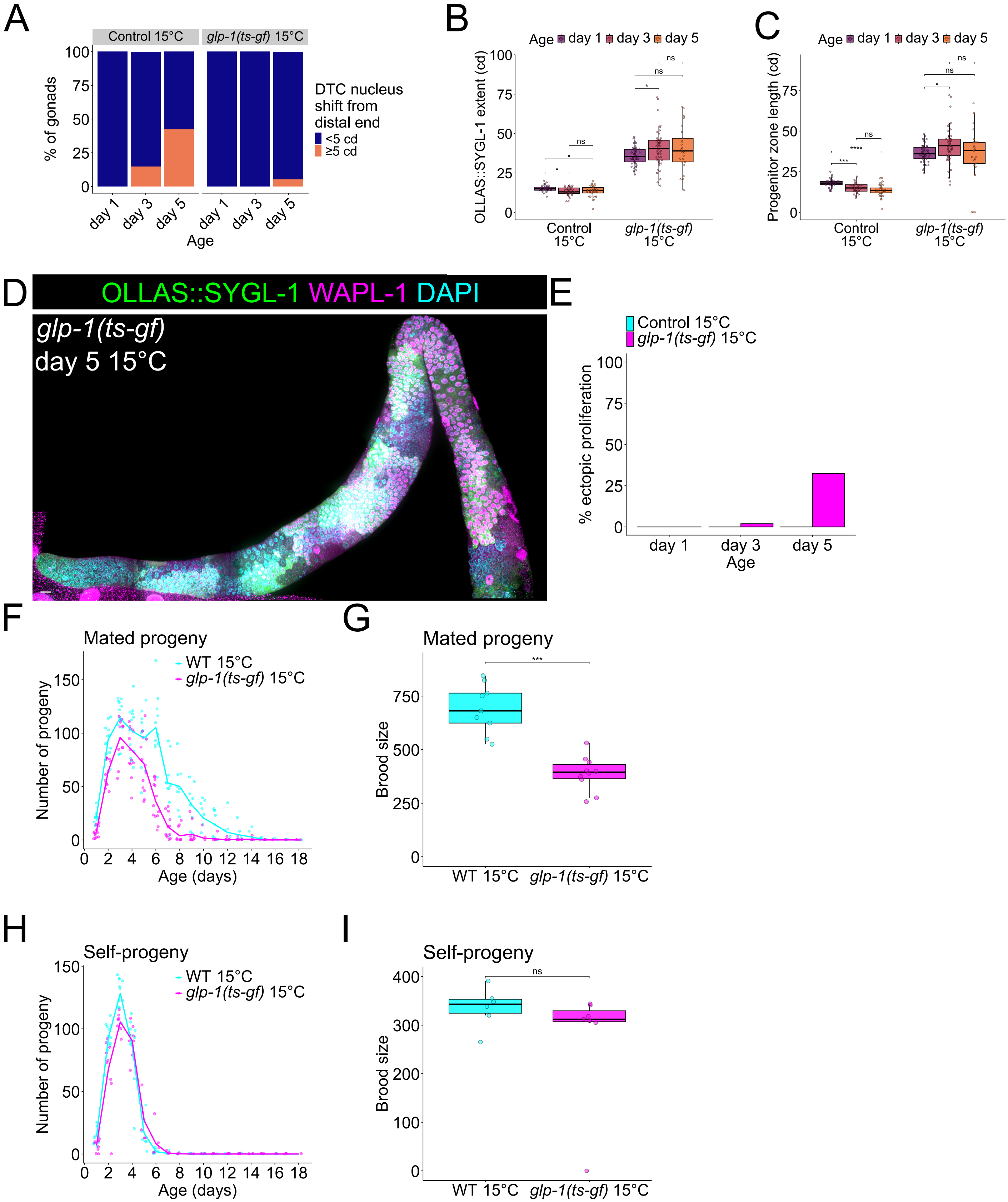

A
Control 15°C
glp-1(ts-gf) 15°C
% of gonads
100
75
50
25
0
day 1
day 3
day 5
day 1
day 3
day 5
Age
DTC nucleus shift from distal end
<5 cd
≥5 cd
B
Age day 1 day 3 day 5
OLLAS::SYGL-1 extent (cd)
100
75
50
25
0
*
*
ns
*
ns
ns
Control 15°C
glp-1(ts-gf) 15°C
C
Age day 1 day 3 day 5
Progenitor zone length (cd)
75
50
25
0
***
****
ns
*
ns
ns
Control 15°C
glp-1(ts-gf) 15°C
D
OLLAS::SYGL-1 WAPL-1 DAPI
glp-1(ts-gf)
day 5 15°C
E
Control 15°C
glp-1(ts-gf) 15°C
% ectopic proliferation
100
75
50
25
0
day 1
day 3
day 5
Age
F
Mated progeny
WT 15°C
glp-1(ts-gf) 15°C
Number of progeny
150
100
50
0
0 2 4 6 8 10 12 14 16 18
Age (days)
G
Mated progeny
***
Brood size
750
500
250
0
WT 15°C
glp-1(ts-gf) 15°C
H
Self-progeny
WT 15°C
glp-1(ts-gf) 15°C
Number of progeny
150
100
50
0
0 2 4 6 8 10 12 14 16 18
Age (days)
I
Self-progeny
ns
Brood size
400
300
200
100
0
WT 15°C
glp-1(ts-gf) 15°C


Figure S7

### Figure S8

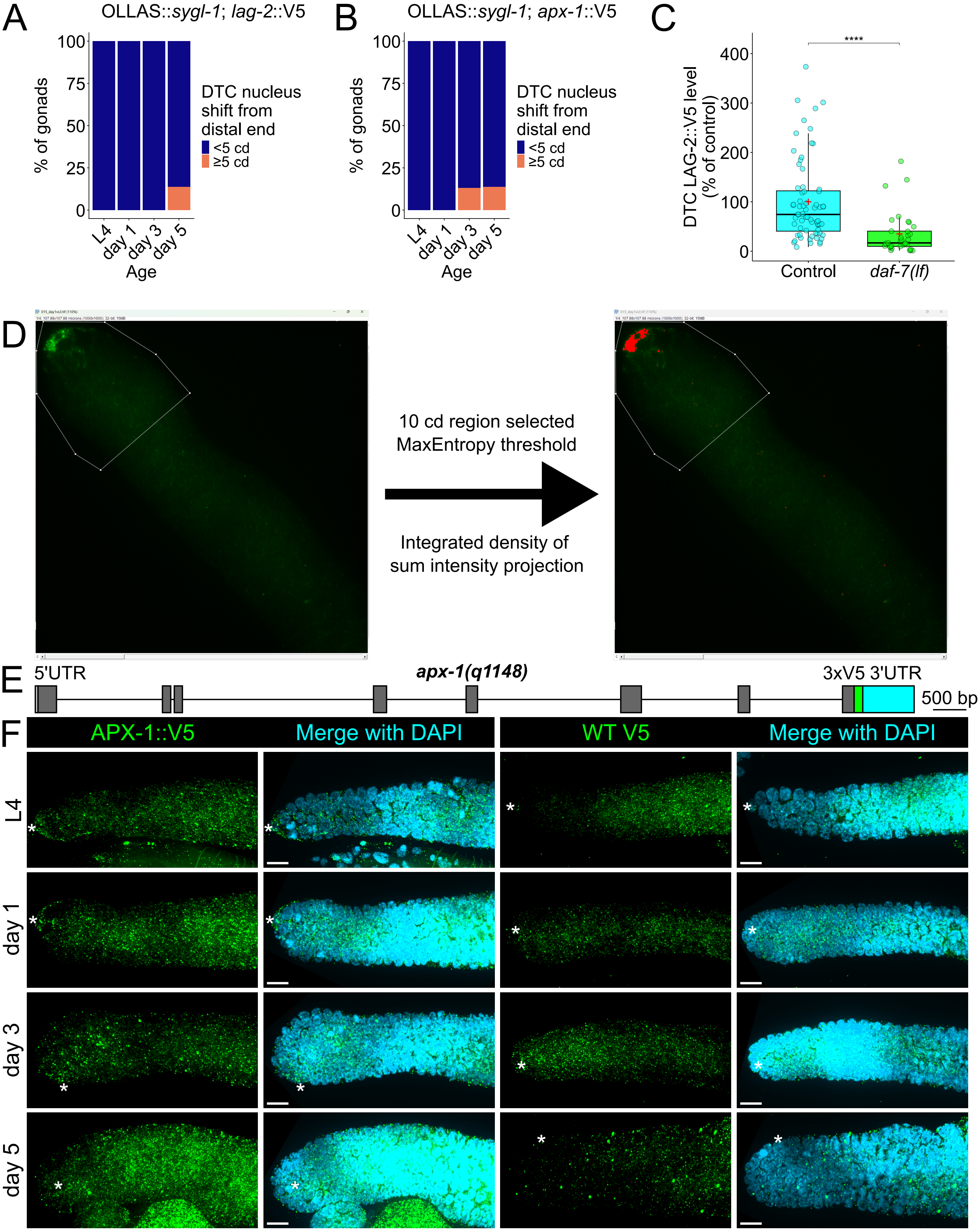

A
OLLAS::sygl-1; lag-2::V5
% of gonads
100
75
50
25
0
L4
day 1
day 3
day 5
Age
DTC nucleus shift from distal end
<5 cd
≥5 cd
B
OLLAS::sygl-1; apx-1::V5
% of gonads
100
75
50
25
0
L4
day 1
day 3
day 5
Age
DTC nucleus shift from distal end
<5 cd
≥5 cd
C
DTC LAG-2::V5 level (% of control)
400
300
200
100
0
****
Control
daf-7(lf)
D
015_day1vs3.tif (110%)
1/4; 107.88x107.88 microns (1000x1000); 32-bit; 15MB
10 cd region selected
MaxEntropy threshold
Integrated density of sum intensity projection
015_day1vs3.tif (110%)
1/4; 107.88x107.88 microns (1000x1000); 32-bit; 15MB
E
5'UTR
apx-1(q1148)
3xV5
3'UTR
500 bp
F
APX-1::V5
Merge with DAPI
WT V5
Merge with DAPI
L4
day 1
day 3
day 5


Figure S8

### Figure S9

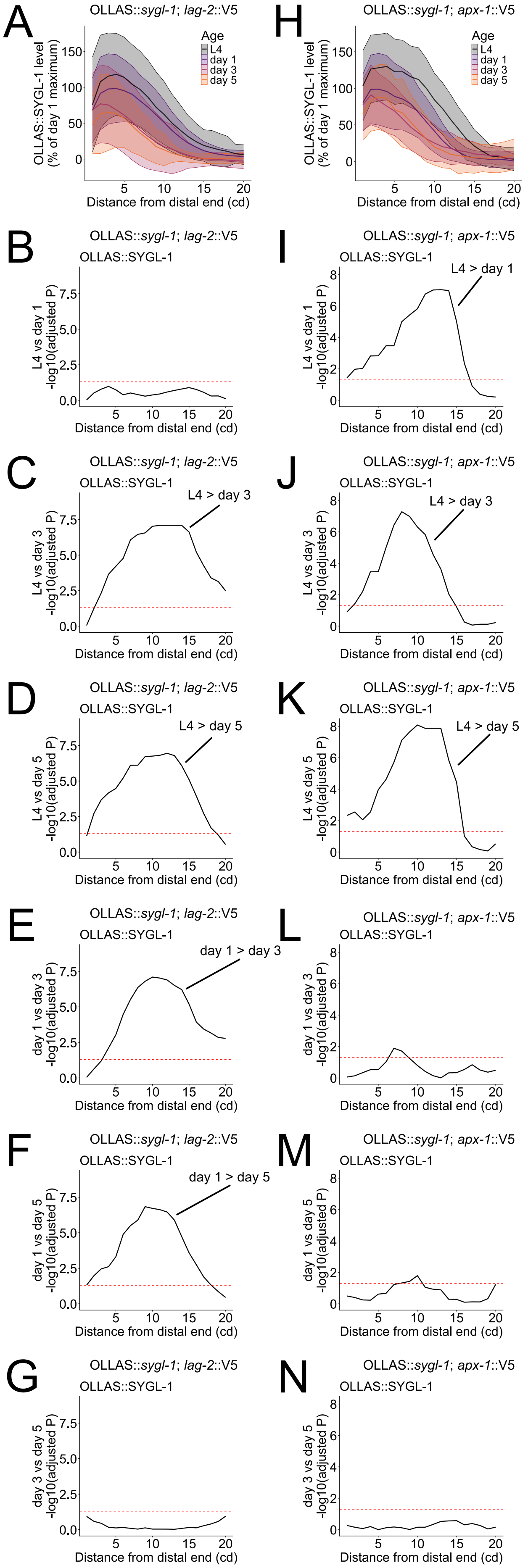

A
OLLAS::*sygl-1*; *lag-2*::V5
OLLAS::SYGL-1 level (% of day 1 maximum)
150
100
50
0
Age
L4
day 1
day 3
day 5
5 10 15 20
Distance from distal end (cd)

B
OLLAS::*sygl-1*; *lag-2*::V5
OLLAS::SYGL-1
L4 vs day 1
-log10(adjusted P)
7.5
5.0
2.5
0.0
5 10 15 20
Distance from distal end (cd)

C
OLLAS::*sygl-1*; *lag-2*::V5
OLLAS::SYGL-1
L4 > day 3
L4 vs day 3
-log10(adjusted P)
7.5
5.0
2.5
0.0
5 10 15 20
Distance from distal end (cd)

D
OLLAS::*sygl-1*; *lag-2*::V5
OLLAS::SYGL-1
L4 > day 5
L4 vs day 5
-log10(adjusted P)
7.5
5.0
2.5
0.0
5 10 15 20
Distance from distal end (cd)

E
OLLAS::*sygl-1*; *lag-2*::V5
OLLAS::SYGL-1
day 1 > day 3
day 1 vs day 3
-log10(adjusted P)
7.5
5.0
2.5
0.0
5 10 15 20
Distance from distal end (cd)

F
OLLAS::*sygl-1*; *lag-2*::V5
OLLAS::SYGL-1
day 1 > day 5
day 1 vs day 5
-log10(adjusted P)
7.5
5.0
2.5
0.0
5 10 15 20
Distance from distal end (cd)

G
OLLAS::*sygl-1*; *lag-2*::V5
OLLAS::SYGL-1
day 3 vs day 5
-log10(adjusted P)
7.5
5.0
2.5
0.0
5 10 15 20
Distance from distal end (cd)

H
OLLAS::*sygl-1*; *apx-1*::V5
OLLAS::SYGL-1 level (% of day 1 maximum)
150
100
50
0
Age
L4
day 1
day 3
day 5
5 10 15 20
Distance from distal end (cd)

I
OLLAS::*sygl-1*; *apx-1*::V5
OLLAS::SYGL-1
L4 > day 1
L4 vs day 1
-log10(adjusted P)
8
6
4
2
0
5 10 15 20
Distance from distal end (cd)

J
OLLAS::*sygl-1*; *apx-1*::V5
OLLAS::SYGL-1
L4 > day 3
L4 vs day 3
-log10(adjusted P)
8
6
4
2
0
5 10 15 20
Distance from distal end (cd)

K
OLLAS::*sygl-1*; *apx-1*::V5
OLLAS::SYGL-1
L4 > day 5
L4 vs day 5
-log10(adjusted P)
8
6
4
2
0
5 10 15 20
Distance from distal end (cd)

L
OLLAS::*sygl-1*; *apx-1*::V5
OLLAS::SYGL-1
day 1 vs day 3
-log10(adjusted P)
8
6
4
2
0
5 10 15 20
Distance from distal end (cd)

M
OLLAS::*sygl-1*; *apx-1*::V5
OLLAS::SYGL-1
day 1 vs day 5
-log10(adjusted P)
8
6
4
2
0
5 10 15 20
Distance from distal end (cd)

N
OLLAS::*sygl-1*; *apx-1*::V5
OLLAS::SYGL-1
day 3 vs day 5
-log10(adjusted P)
8
6
4
2
0
5 10 15 20
Distance from distal end (cd)


Figure S9
